# A national assessment of the habitat composition and biodiversity of school grounds

**DOI:** 10.64898/2026.12.12.773551

**Authors:** Victoria J. Burton, Giuliana Sinclair, Alexa Varah, Michael J. O. Pocock, Andy Purvis, Lucy D. Robinson

## Abstract

Educational settings represent a substantial but understudied component of England’s green infrastructure. Collectively, school grounds occupy an area comparable to that of England’s smaller national parks and can deliver co-benefits, including biodiversity conservation, improved learner wellbeing and nature connectedness, and opportunities for environmental learning. Yet the habitat composition and biodiversity potential of educational sites remain poorly understood at the national scale and are largely absent from habitat monitoring programmes. This omission creates an evidence gap in our understanding of habitat distribution and biodiversity potential.

Using habitat mapping data from 425 educational settings participating in the National Education Nature Park programme, we quantified habitat composition and estimated biodiversity across educational settings in England. Habitat-specific biodiversity estimates were derived from published biodiversity datasets and used to calculate a biodiversity index. We then examined relationships between biodiversity potential, habitat diversity, outdoor area, and urbanisation context.

Mapped sites contained substantial green space, with a median greenspace cover of 83.5% although variation was observed among sites. School grounds supported a mixture of habitats and wildlife-friendly features. Playing fields and lawns, metal fences and single trees comprised the most extensive mapped habitat types. Larger outdoor areas supported a greater diversity of habitats and exhibited higher modelled biodiversity. Rural sites had higher biodiversity index values than urban sites. Habitats associated with high predicted richness included woodland, bushes, and grasslands.

Our findings provide the first national-scale baseline assessment of habitat composition and biodiversity potential in English school grounds. The results highlight the importance of retaining and enhancing outdoor educational spaces and suggest that increasing habitat diversity could contribute to biodiversity gains. Our study establishes a framework for monitoring and evaluating future interventions, including tree planting and other nature-recovery actions implemented through educational programmes.

## 3 Introduction

Educational settings, including schools, colleges and nurseries (hereafter, ‘school grounds’), are multifunctional spaces that vary greatly in size, habitat diversity and quality (Harvey, Gange and Harvey, 2020; Howlett and Turner, 2023), but are united by their role in providing opportunities for education, exercise, and play. They are ubiquitous across the country, in both urban and rural areas. Altogether, school grounds form a large area of land (in England, approximately 514 km² (Department for Education, 2021), comparable to a small National Park (New Forest National Park Authority, 2010)), so represent a significant opportunity to address both ecological and societal challenges. School grounds have been largely overlooked for conservation but could contribute to national ambitions for nature recovery – from positive actions in small areas of hard surface, through to larger areas of ‘rewilding’ in more substantial grounds. The actions supporting nature recovery could also benefit nature connectedness for young people an the wider school community. Indeed increasing nature in school sites is associated with improved learning (Mann *et al*., 2022), better regulation of learner behaviour and enhanced wellbeing (Chawla, 2020; Montgomery *et al*., 2024; Ly and Vella-Brodrick, 2024).

Despite this potential for both biodiversity and human benefits, the habitats and land use within school grounds are poorly studied. The few existing published surveys indicate that many schools contain features such as trees, grassland, and ponds (Harvey, Gange and Harvey, 2020), while local studies show high variability in green space availability (Howlett and Turner, 2023). Given that habitat loss and degradation are major drivers of biodiversity decline (Newbold *et al*., 2015; IPBES *et al*., 2019; State of Nature Partnership, 2023), monitoring habitat extent and condition is essential for understanding and addressing biodiversity loss, and for informing conservation policy. However, compared to species-level monitoring, habitats remain relatively under-recorded, particularly outside statutory protected areas (Barnes *et al*., 2025); no systematic, in situ national assessment of school habitats has been published for England or elsewhere.

National policy commitments, including the creation or restoration of over 500,000 hectares of wildlife-rich habitat in the UK by 2042 (State of Nature Partnership, 2023; UK Government, 2026a) and the “30 by 30” target to protect 30% of land and sea by 2030, require action across wider landscapes beyond designated sites. This includes areas that may contribute to biodiversity conservation as Other Effective Area-Based Conservation Measures (OECMs), creating the need for robust evidence on habitat distribution and condition in currently under-surveyed environments.

Although habitats are not always reliable proxies for biodiversity (Marshall *et al*., 2024; Duffus *et al*., 2025), environmental surrogates such as habitat extent and condition can support large-scale biodiversity assessment where consistent species data are difficult or not cost-effective to obtain (Lindenmayer *et al*., 2015). Much of the species information used for biodiversity monitoring is collected through voluntary biological recording and citizen science initiatives, which contribute substantial biodiversity datasets. For example, citizen scientists have generated more than half of all species occurrence records available through GBIF (Chandler *et al*., 2017), and citizen science data contribute to the measurement of many Essential Biodiversity Variables used to track progress towards the Convention on Biological Diversity’s legally binding targets (Chandler *et al*., 2017). The potential for citizen science to support habitat monitoring is increasingly recognised (Barnes *et al*., 2025) but not yet implemented in most citizen science programmes. Expanding habitat recording through citizen science approaches could improve understanding of species distributions, complement Earth Observation data, and address spatial and taxonomic biases in biodiversity datasets, particularly in landscapes that are not routinely surveyed.

Species recording (Boakes *et al*., 2016) and habitat quality assessment (Bailey, Joseph *et al*., 2022) data remain biased towards protected areas and biodiversity hotspots, despite growing recognition that biodiversity conservation depends on the management of landscapes beyond formally protected areas, including OECMs and other, human-dominated, landscapes. Achieving landscape-scale nature recovery requires better evidence from these under-recorded landscapes (Bailey, Joseph *et al*., 2022), and policy and planning mechanisms increasingly recognise that nature recovery must occur within the everyday places where people live, learn and work. For example, in England, mechanisms such as Biodiversity Net Gain requirements (introduced under the Environment Act 2021 “Environment act 2021” (2021)) and Local Nature Recovery Strategies (“The Environment (Local Nature Recovery Strategies) (Procedure) Regulations 2023,” 2023), aim to identify opportunities for habitat creation, enhancement and connectivity, creating a growing demand for data from currently under-surveyed environments. School grounds provide useful examples of such human-dominated landscapes. They are widespread, include a variety of habitats (Harvey, Gange and Harvey, 2020) and experience high levels of amenity use, yet they are largely absent from national habitat monitoring efforts. This absence represents an important evidence gap in our understanding of both habitat distribution and biodiversity potential.

At the same time, children and young people are spending less time in nature than previous generations (Soga and Gaston, 2016), with implications for both wellbeing and future support for conservation (Miller, 2005; Chawla, 2020; Soga and Gaston, 2024). Recognising the need for systemic change (Díaz *et al*., 2019; Dasgupta, 2021), the Department for Education established the National Education Nature Park programme, which supports nurseries, school and colleges to improve their grounds for nature while engaging learners in environmental action, citizen science monitoring and quality climate education (Hazell and Clarke, 2024). Participation in these activities can promote positive environmental education outcomes, including environmental knowledge, skills and stewardship (Ballard, Lindell and Jadallah, 2024). Citizen science can also strengthen nature recovery by generating locally relevant ecological evidence while enabling participants to take informed action to improve habitats within their own communities (McKinley *et al*., 2017; Sharma *et al*., 2019). This is particularly valuable in educational settings, where participants can directly apply monitoring results to habitat enhancement and management decisions, gaining skills while contributing both to biodiversity monitoring and nature recovery. However, the lack of baseline information can constrain both ecological understanding and effective intervention.

Here, we address this gap by presenting the first national-scale analysis of habitats in schools across England. Using community-collected habitat data from the National Education Nature Park,we combine observed habitat types with large-scale global models of habitat–species relationships (estimated using the PREDICTS database (Hudson *et al*., 2014) and published syntheses) to generate a baseline estimate of biodiversity for England’s school grounds. Such a baseline can be used to identify opportunities for habitat improvement, inform decision-making, and provide a reference point against which to subsequently record change. At this stage, analyses of the model-derived biodiversity estimates are exploratory, examining patterns and relationships in the predicted values to assess whether the modelling approach produces ecologically plausible outcomes. This approach provides a framework for characterising the habitats and potential biodiversity of educational sites, while demonstrating how community-generated data can be used to support large-scale biodiversity assessment.

## 4 Materials and methods

### 4.1 Data collection and programme framework

The National Education Nature Park (hereafter ‘Nature Park’) launched in England in October 2023, empowers educators, children and young people to improve their nursery, school or college grounds for people and wildlife (Burton *et al*., 2024). Supported by quality-assured curriculum resources, educators and learners undertake iterative habitat creation and enhancement activities to improve biodiversity within their settings. Age-appropriate surveys enable learners to participate in citizen science, generating biodiversity records to monitor changes in their sites over time. Participation follows a structured but non-prescriptive five-step cycle (Figure 1), beginning with baseline habitat mapping (“Getting to know your space”) using bespoke GIS-based digital tools developed by Esri UK (Esri Inc., 2026), followed by habitat and species monitoring.

**Figure 1:**
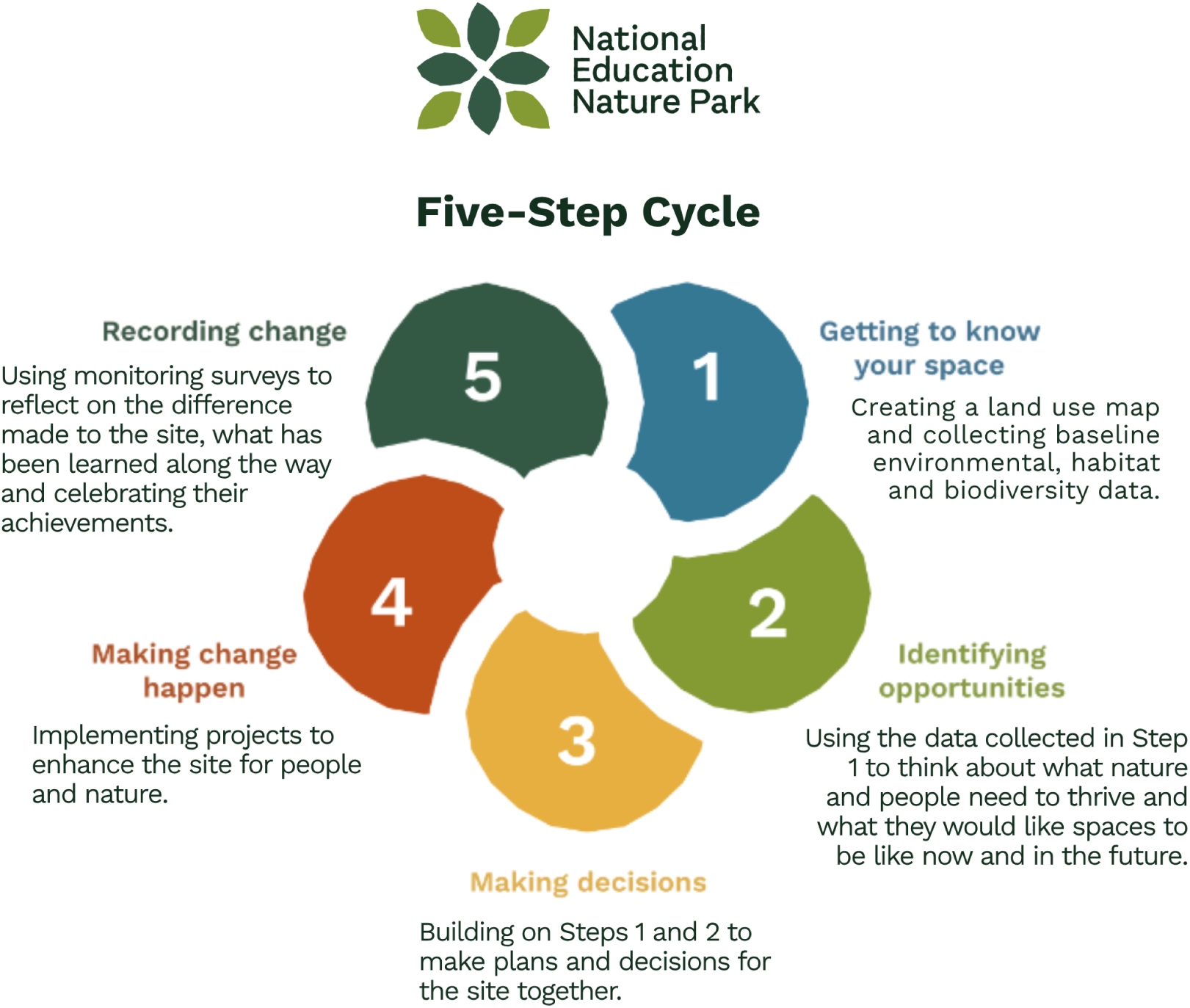
The National Education Nature Park Five-Step Cycle.

Participation in the programme is free and voluntary, and educational settings progress through the programme at their own pace. Engagement is largely self-guided and supported through curriculum-aligned activities, webinars and online resources.

### 4.2 Habitat mapping and classification

Educators register for the programme online and use a free digital mapping tool to define and map the boundary of their nursery, school or college site. Within this site boundary, habitats are identified and mapped by participants (educators and learners working together), supported by curriculum-linked activities and habitat identification flowcharts available on the Nature Park website (“Habitat mapping: A Nature Park guide,” 2026). Habitat features were mapped using the bespoke Nature Park Habitat Mapper GIS tool, which allows polygons, lines and point features to be drawn and classified. A habitat schema comprising 41 habitat types nested within 10 broad habitat groups, and 15 wildlife or sustainability features (e.g. bird boxes and water butts) is used. We derived schema from the UKHab classification system (UKHab Ltd, 2023) and the Urban Greening Factor framework (Greater London Authority, 2023), providing a standardised approach to habitat classification in urban and peri-urban environments. Habitats were additionally classified as green (terrestrial habitats or features installed to support nature), blue (freshwater habitats or water features), or grey (other features) for analyses of site greenness (Table A1).

### 4.3 Quality assurance

Newly added site boundaries were assessed regularly for spatial accuracy through comparison with high-resolution satellite imagery. Boundaries were considered acceptable if they aligned within approximately 10 m of the visible site perimeter. Common issues included overlapping boundaries, incomplete site coverage, and misalignment with visible site features. Errors were corrected directly by Nature Park staff, whenever possible; otherwise, participants were asked to revise their submissions. All spatial habitat data underwent routine quality control, including the identification and correction of invalid geometries such as empty geometries, self-intersections, and holes.

### 4.4 Spatial data processing

Spatial datasets, including site boundaries and habitat mapping data, were stored in ArcGIS Online (Esri Inc., 2026) and extracted via an internal application programming interface (API) for analysis in Python (Python Software Foundation, 2021). Data were cleaned prior to processing following the quality assurance procedures described above. Each setting was assigned a rural or urban category based on the Office for UK’s National Statistics Rural Urban Classification (RUC) of its corresponding Output Area. Under the RUC, Output Areas are classified as urban if they have a high density of residential addresses or intersect a built-up area with a resident population of 10,000 or more (Office for National Statistics, 2026).

### 4.5 Estimation of mapped habitat coverage

Total site area was derived from the participant-defined site boundary. Building footprints (obtained from Ordnance Survey (2026), minus any mapped green roofs that intersected with building footprints), were subtracted from this area to derive the total outdoor area, defined as the area of the site not occupied by buildings and therefore available for habitat mapping. ‘Mapping completeness’ was quantified as the proportion of outdoor area covered by habitat area added to the map by participants.

### 4.6 Calculation of habitat areas

Where habitats were mapped as polygons, such as areas of grassland or playgrounds, effective habitat area was equal to the mapped polygon area. To remove overlaps among habitat features, polygons were flattened by intersecting and dissolving overlapping geometries into a mutually exclusive set of polygons using *st_union* from the *sf* package (Pebesma, 2018; Pebesma and Bivand, 2023) in R (R Core Team, 2025). Polygon areas were then calculated from the resulting geometries.

Point and linear features were treated differently. For linear features, such as hedges, effective habitat area was estimated as feature length multiplied by an assumed width of 1 m. For point features, effective habitat area was assigned using an assumed footprint area. For single trees, footprint estimates were refined using canopy polygons from the Bluesky National Tree Map™ (NTM™) (Bluesky International Ltd., 2021), which provides the location, height, and canopy extent of trees and bushes over 3 m in height across Great Britain. Mapped single trees were spatially joined to NTM canopy polygons in Python and, where a tree intersected a canopy polygon, the canopy polygon area was used as its footprint area. Trees without a corresponding NTM canopy polygon, and all other point features, were assigned a nominal area of 1 m².

### 4.7 Habitat diversity

The total number of mapped habitat features (including point, line and polygon features) was calculated for each school site. Habitat richness was calculated as the number of distinct habitat types recorded within each site. Habitat diversity was quantified using the Shannon habitat diversity index (*H*^′^) based on the proportional area of each habitat type within a site, calculated as:

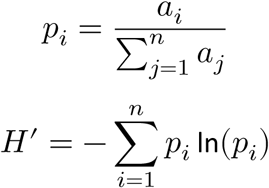

where *a_i_* is the area of habitat *i*, *p_i_* is the proportion of total habitat area represented by thehabitat *i*, and *n* is the number of habitats recorded within the site. The value of *H*^′^ increases with the number of habitat types prsent and with a more even distribution of habitat area among them.

### 4.8 Estimating biodiversity based on habitat

To estimate the biodiversity value of educational settings, we combined learner-generated habitat maps with habitat-specific estimates of taxon richness derived from the PREDICTS (Projecting Responses of Ecological Diversity In Changing Terrestrial Systems) database (Hudson *et al*., 2014). Richness estimates were assigned to mapped habitats and used to generate a site-level biodiversity index for each educational setting (Figure 2). This approach was adapted from Phillips, Knapp and Purvis (2017).

**Figure 2:**
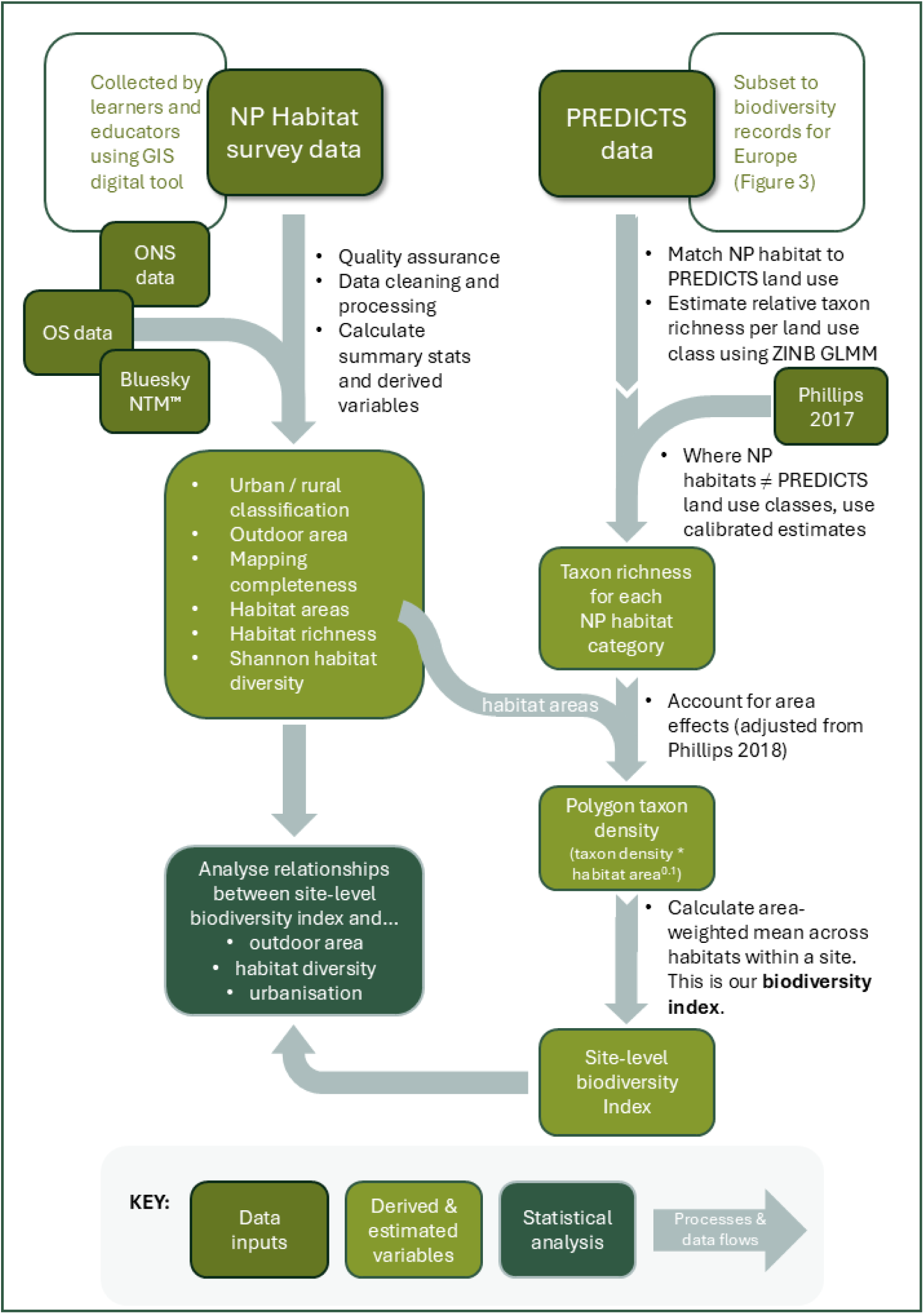
Methods workflow illustrating the estimation of a site-level biodiversity index. For each school, the biodiversity index was calculated as the area-weighted mean of model-estimated taxonomic richness. NP, Nature Park; ONS, UK’s Office for National Statistics; OS, Ordnance Survey; PREDICTS, Projecting Responses of Ecological Diversity In Changing Terrestrial Systems; ZINB GLMM, zero-inflated negative binomial generalised linear mixed model, NTM, National Tree Map. See the main text for additional methodological details.

The PREDICTS database is a global compilation of published biodiversity surveys conducted across sites of different land use and management intensity (Hudson *et al*., 2014). The database has a hierarchical structure. The highest level of the hierarchy is a *source*, which typically correspond to a single paper. Each source may contain one or more *studies*, representing groups of records collected using a common sampling methodology. Some studies are subdivided into *spatial blocks*, which capture geographically distinct sampling areas within a study. The lowest level of the hierarchy is the *site*, representing a location where biodiversity was sampled. Each study contains at least two sites representing contrasting land-uses and/or management intensities. Further details of the database structure and assembly are provided by Hudson *et al*. (2014).

An extract of the PREDICTS database obtained in July 2026 was filtered to the United Nations Western, Northern and Southern Europe subregions to ensure inclusion of taxa representative of England, as the United Kingdom alone did not provide sufficient coverage across all land-use classes, with some classes containing fewer than 100 sites. To minimise pseudoreplication, duplicate records within a study, defined as those sharing the same coordinates, land-use class and intensity, and sampling dates, were merged. Within-sample taxon richness was calculated as the number of differently-named taxa recorded at a given site in a standardised sampling unit (equivalent to species density (Gotelli and Colwell, 2001)). Because taxonomic resolution varied among studies, taxa included species, genera, and morphospecies. Richness estimates should therefore be interpreted as taxon richness rather than species richness. Studies containing a single taxon were excluded, as richness could not be calculated.

Habitats recorded in the Nature Park dataset were aligned with PREDICTS land-use classes by consensus between V.J.B., A.P., and S.C. (Table A2). PREDICTS cropland sites identified as growing fruit and vegetables were equated to ‘food growing’ areas in the Nature Park dataset. Perennial cropland sites alighned with orchards, while annual and nitrogen-fixing cropland sites were pooled owing to the small number of observations available for nitrogen-fixing cropland. Land-use classes in PREDICTS without a reasonable Nature Park equivalent were retained because they contributed to the within-study comparisons used to estimate habitat-specific biodiversity coefficients. Excluding these classes substantially reduced the number of available comparisons and prevented model convergence. The final dataset comprised 11,182 samples from 216 sites across 133 sources (Figure 3, Table A3).

**Figure 3:**
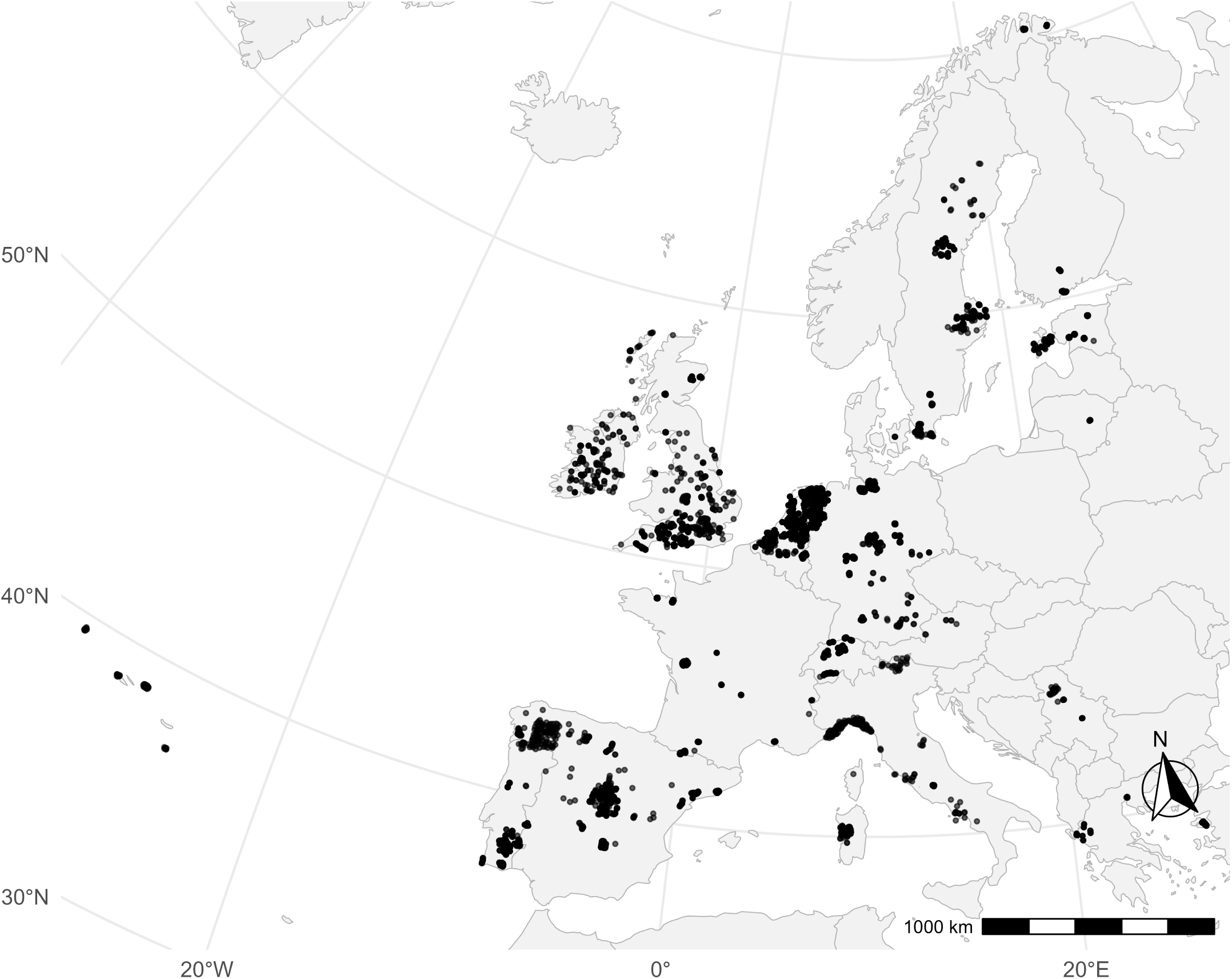
Locations of PREDICTS sites used to derive habitat-based biodiversity estimates.

We fitted a zero-inflated negative binomial (ZINB) generalised linear mixed model (GLMM) using *glmmTMB* (Brooks *et al*., 2017) in R (R Core Team, 2025) to estimate taxon richness for each land use type, with primary vegetation as the baseline land use. Taxon richness was modelled as a function of land use and use intensity, with study (SS), spatial block nested within study (SSB), and dominant major taxonomic group (Taxon_fold_ss) included as random intercepts to account for non-independence among observations and variation in richness among taxa. Inclusion of dominant major taxonomic group as a random effect substantially improved model fit (χ² = 45.7, df = 1, p < 0.001); however, richness estimates differed by less than 0.3% between the models for all land uses (Table A4), indicating that the observed land-use patterns were robust to taxonomic variation. A zero-inflation term was included to accommodate excess zeros in the response variable. Model fit was assessed using simulation-based residual diagnostics implemented in the DHARMa package (Hartig, 2026). Diagnostic plots and tests indicated that model assumptions were broadly met, with no evidence of residual overdispersion or unmodelled zero inflation. The fitted model was used to generate taxon richness estimates while accounting for variation among studies and sampling locations within the PREDICTS database.

Mean taxon richness and 95% confidence intervals were obtained as estimated marginal means from the fitted model using the *emmeans* package (Lenth and Piaskowski, 2026) for each land use type. Estimates were back-transformed to the response scale. These estimates represent relative differences in taxon richness among land use types rather than absolute richness values at a standardised sampling area.

Where there were no equivalent PREDICTS data for several Nature Park habitat categories, richness estimates were derived from Phillips, Knapp and Purvis (2017). Because these estimates were derived using different sampling methods and spatial scales, they could not be used directly. Therefore, these richness estimates were calibrated against corresponding estimates from PREDICTS using a linear regression constrained through the origin.

The calibration was based on four habitats represented in both datasets (Table A5). Richness estimates from Phillips, Knapp and Purvis (2017) were consistently higher than those derived from PREDICTS, indicating a systematic difference in scale between the datasets. The calibration model was:

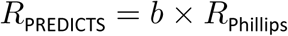

where *b* is the estimated scaling coefficient and *R* is taxon richness. The coefficient was estimated from the four matched habitat types and was subsequently applied to all richness estimates derived from Phillips, Knapp and Purvis (2017). Biodiversity indices calculated using mean ratio and pooled ratios were almost identical to those obtained using the primary scaling approach (all pairwise Pearson correlations > 0.999; Table A6), indicating that the choice of scaling method had a negligible influence on estimated site-level biodiversity. Even after calibration, predicted richness values for freshwater habitats remained implausibly low relative to other habitat types, suggesting that the relationship between the two datasets was not appropriate for these habitats. Wetland habitats were therefore excluded from statistical analysis and only reported descriptively. For Nature Park habitats lacking available richness estimates, values were assigned by consensus between V.J.B. and A.P. These habitats were given values of zero, negligible or low richness according to their expected contribution to terrestrial biodiversity. Table A2 summarises the habitats included in the analysis, their associated richness values, and the evidence or assumptions used in their derivation. Because taxon density within a patch of habitat is expected to scale as the 0.1 power of the patch’s area (Phillips *et al*., 2018), we estimated taxon density for each polygon according to:

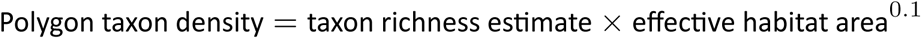

Site-level taxon density was summarised as the area-weighted mean of model-estimated polygon taxon density estimates (henceforth ‘biodiversity index’) across all habitat features in a school’s grounds, such that larger habitat features contributed more to the site-level biodiversity index than smaller features.

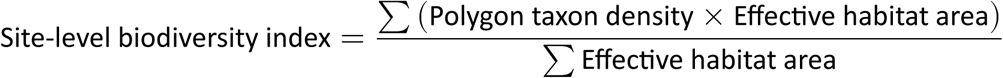

This index is a measure of average local taxon richness (*α* richness) that can be compared over time or among alternative possible designs for a site. Capturing total taxon richness of a site (*γ* richness) in an index would require more information on taxon turnover between habitat types than is currently available.

### 4.9 Modelling of biodiversity potential in school grounds

To understand the factors driving estimated biodiversity value across educational settings, we modelled site-level biodiversity index values in relation to three hypothesised determinants: the extent of outdoor area available, the diversity of habitats present within sites, and the degree of surrounding urbanisation. We also tested whether the effects of outdoor area and habitat diversity varied across levels of urbanisation.

Analyses were restricted to sites with more than 80% of their outdoor area mapped (hereafter, ‘mapped sites’). Metrics are reported as medians and interquartile ranges (IQRs). Differences in polygon taxon density among habitat types were assessed using a Gaussian linear model with habitat type as a categorical predictor and log-transformed effective area as a covariate. Multicollinearity was assessed using variance inflation factors and was low (all VIFs < 2). Log-transformed outdoor area and Shannon habitat diversity (*H*^′^) were mean-centred prior to analysis. Site-level biodiversity index values were modelled as a function of outdoor area, Shannon habitat diversity, urbanisation category, the number of habitat features mapped, and their pairwise interactions using a Gaussian linear model. Model simplification proceeded by sequential removal of non-significant interaction terms using F-tests comparing nested models (*drop1* in R), beginning with the highest-order interactions and following the principle of marginality. The final model retained only terms that improved model fit and a single interaction between outdoor area and habitat diversity. Model assumptions, including normality and homogeneity of residuals were assessed through visual inspection of diagnostic plots. Potentially influential observations were identified using Cook’s distance, and model robustness was evaluated through sensitivity analyses that excluded these observations (Table A7). The relative importance of predictor variables was assessed using the *lmg* metric (decomposition of *R*^2^ averaged across predictor orderings) implemented in the *relaimpo* package (Groemping, 2007).

## 5 Results

### 5.1 What habitats are present on educational sites?

As of 8 December 2026, a total of 2,431 sites had started habitat mapping and 425 had mapped more than 80% of their outdoor area (‘mapped sites’). Among mapped sites, playing field or lawn accounted for the largest mapped area, metal fence accounted for the greatest mapped linear feature, and single trees were the most frequently mapped point feature. The features mapped least frequently were water feature, reedbed and rain garden (Figure 4).

**Figure 4:**
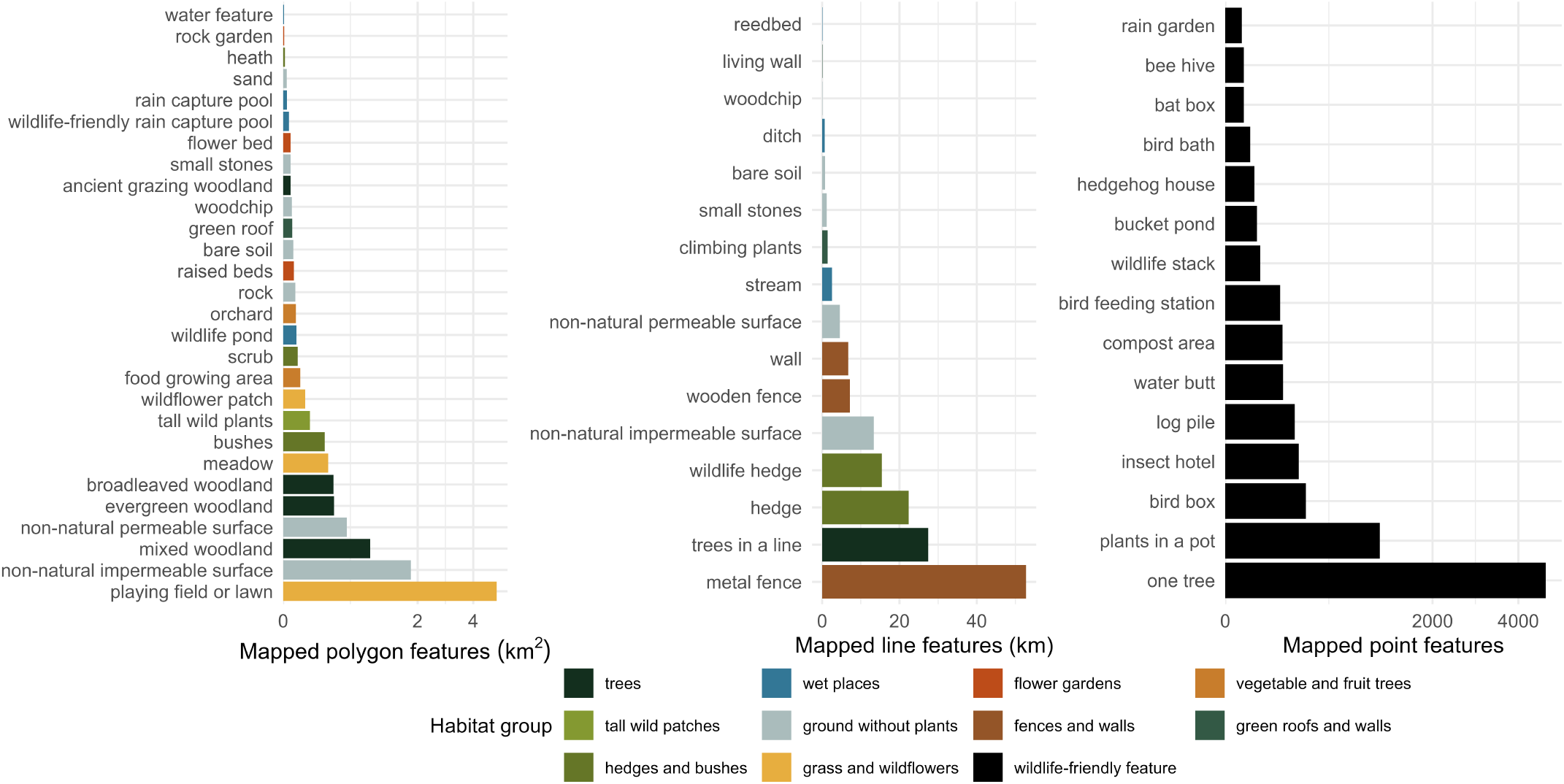
Extent of the three habitat features (polygons, lines and points) in mapped sites. Habitat area and points are displayed on a square-root scale to improve visualisation of habitats spanning a wide range. Habitat groups are colour-coded according to the legend.

Mapped sites were predominantly green, with a median of 83.5% of outdoor area classified as green areas (IQR 75-90.7%), although there was substantial variation among sites. The proportion of mapped linear features classified as green was even more variable, with a median of 51% (IQR 9.4-100%; Figure 5).

**Figure 5:**
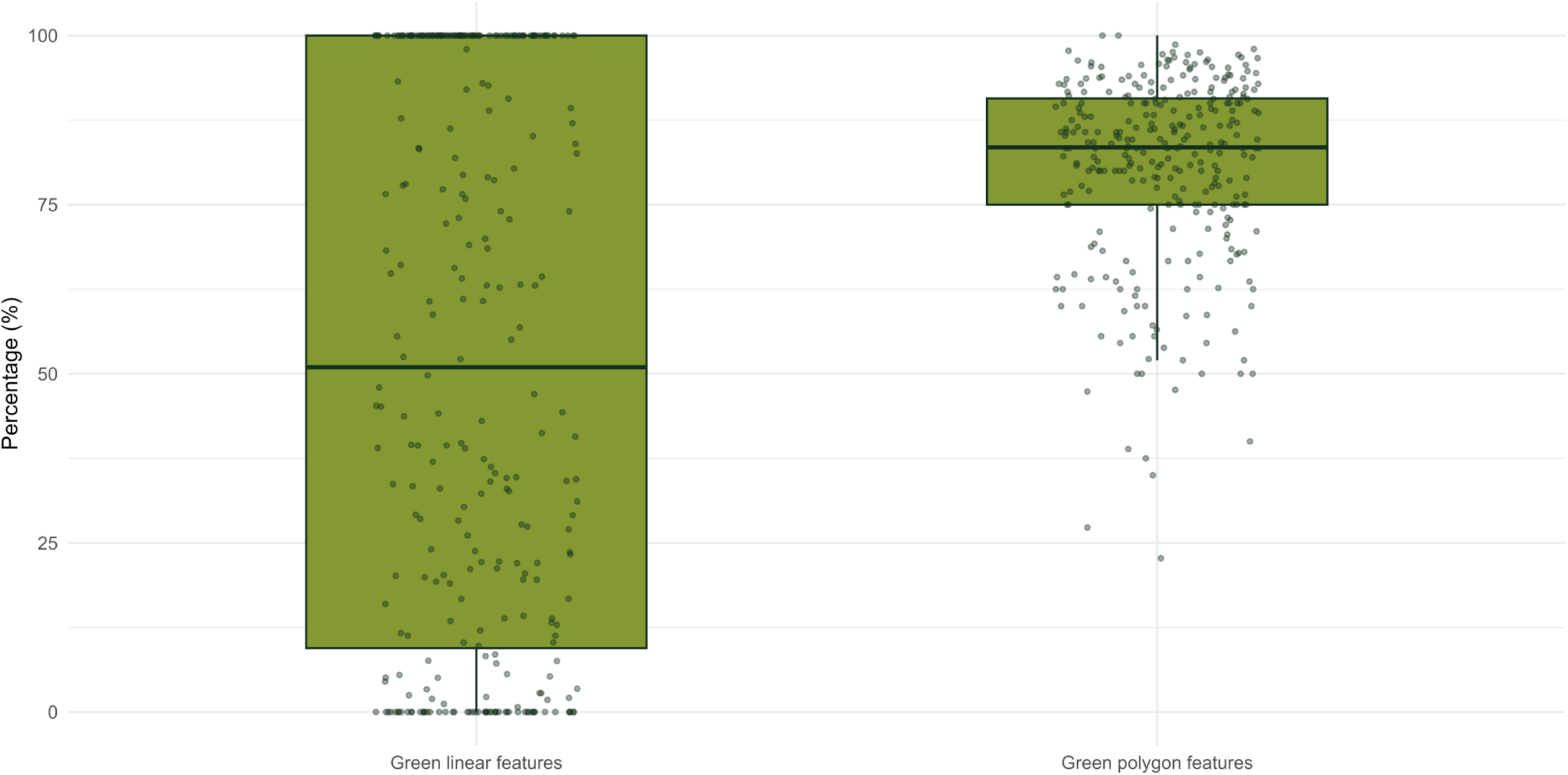
Distribution of the percentage of school grounds mapped as green areas and the percentage of mapped linear features classified as green (e.g. hedgerows and tree lines) across the mapped sites. Boxes show medians and interquartile ranges, whiskers extend to 1.5 × the interquartile range, and points represent individual schools.

### 5.2 Biodiversity estimates based on habitat

#### 5.2.1 Which habitats contribute the most to biodiversity?

First, we evaluated polygon taxon density among habitat types while accounting for differences in total mapped area across school grounds. After accounting for area, predicted varied substantially among habitat types (Figure 6). Bushes, playing fields or lawns, meadows and orchards had the highest predicted polygon taxon density.

**Figure 6:**
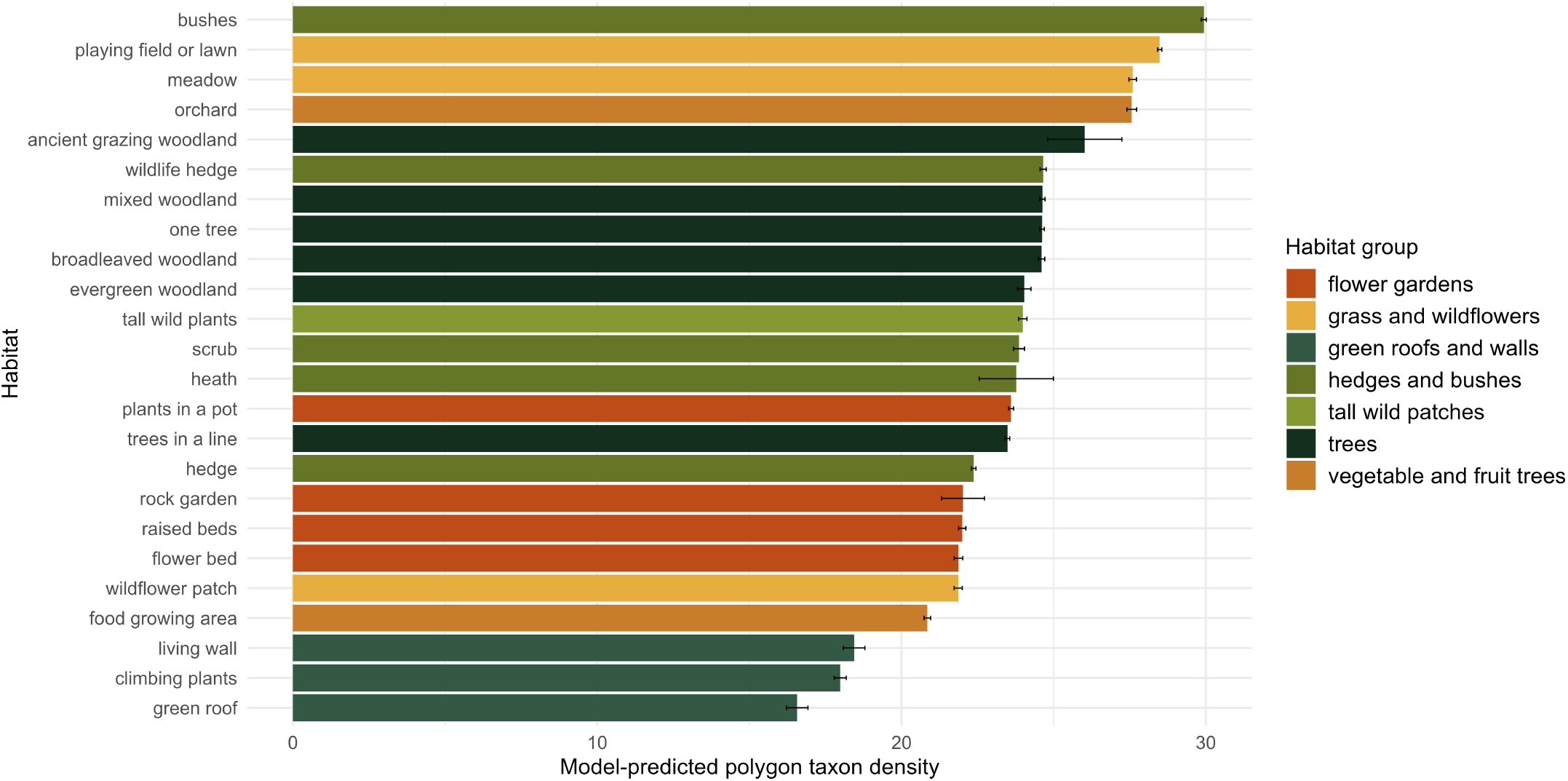
Modelled polygon taxon density for habitat types in mapped sites. Values represent model-predicted polygon taxon density after accounting for effective area. Bar colours indicate habitat groups, and error bars represent 95% confidence intervals around the estimated polygon taxon density. Habitats assigned zero, small or negligible richness values and therefore not modelled (Table 2) are omitted for clarity.

To place these rankings in context, we next examined the relationship between habitat area and polygon taxon density across habitat types. Some habitats achieved high richness because they were widespread and extensive, whereas others supported relatively high richness despite occupying small areas (Figure 7). Although playing fields and lawns supported one of the highest estimated levels of polygon taxon density, the density-area relationship revealed that this habitat also tended to occupy large areas and occur frequently across educational sites. Bushes, orchards and meadows fell above the fitted density-area relationship, suggesting that these habitats may provide a relatively high biodiversity value per unit area. In contrast, green roofs and evergreen woodland fell below the fitted relationship.

**Figure 7:**
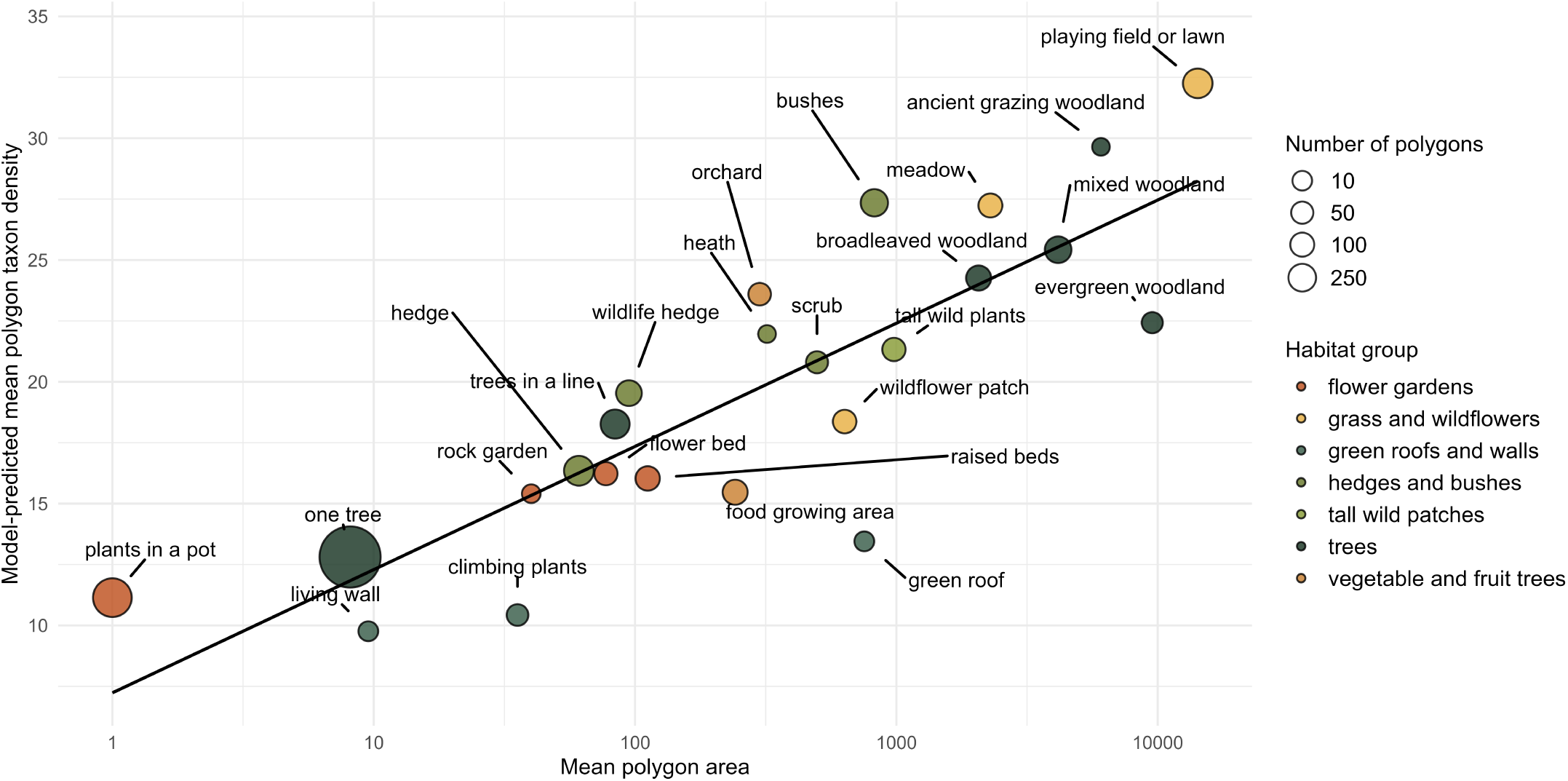
Bubble plot of mean polygon area and richness for habitat types in mapped sites. Values represent model-predicted mean polygon taxon density. Bubble sizes indicate the number of polygons within each habitat type, and bubble colours indicate habitat groups. Habitat types assigned zero, small, or negligible taxon richness values rather than being explicitly modelled (Table A2) are omitted for clarity. The black line represents a fitted linear regression of mean richness against mean polygon area. Habitat types above the line have higher predicted richness than expected given their mean polygon area, whereas habitat types below the line have lower predicted richness than expected.

### 6 What drives PREDICTS estimated biodiversity value in school grounds?

In the final model the site-level biodiversity index was significantly explained by outdoor area, the number of habitat features mapped, whether the setting’s location was urban or rural, and the interaction between outdoor area and habitat diversity (Table 1), (F(5, 419) = 151.8, p < 0.001), with the model explaining 64% of the variation in the biodiversity index (adjusted R² = 0.64). Relative importance analysis indicated that outdoor area was the dominant predictor of the biodiversity index, accounting for 91.6% of the explained variance. Urbanisation category accounted for 4%, while the interaction between outdoor area and habitat diversity accounted for 3.8%. The number of habitat features mapped and Shannon Index habitat diversity accounted for only 0.6% and 0.1% of explained variance, respectively.

**Table 1:** Linear model examining the effects of site area, habitat diversity and level of urbanisation on site-level biodiversity index. Urban schools were used as the reference category for level of urbanisation. Continuous predictors were centred prior to analysis. Coefficients are unstandardised estimates (β).

| Predictor | Estimate | SE | t | p |
|---|---|---|---|---|
| Intercept | 19.94 | 0.45 | 44.14 | <0.001 |
| Outside space | 6.16 | 0.26 | 23.81 | <0.001 |
| Habitat diversity (Shannon Index) | -0.79 | 0.68 | -1.16 | 0.247 |
| Number of habitat features mapped | -0.03 | 0.01 | -2.42 | 0.016 |
| Urbanisation (rural, compared to urban) | 3.96 | 0.72 | 5.52 | <0.001 |
| Outside space × habitat diversity | -2.52 | 0.49 | -5.17 | <0.001 |

**Table 2:** Site-level biodiversity index of educational sites by urbanisation category for mapped sites. n = number of sites. Figures are medians with interquartile ranges.

| Urbanisation category | n | Site-level biodiversity index | Habitat features mapped | Habitat diversity (Shannon) | Outside space (m²) |
|---|---|---|---|---|---|
| Urban | 347 | 20.88 (12.50-26.32) | 21.00 (11.00-36.50) | 1.09 (0.82-1.34) | 14,341 (8,593-27,123) |
| Rural | 78 | 22.73 (19.40-26.98) | 23.00 (12.00-35.75) | 1.18 (0.90-1.45) | 11,317 (7,240-18,754) |

Rural schools had, on average, less outdoor area than urban schools (Table 2), but a higher median habitat diversity and biodiversity index. There was a significant interaction between outdoor area and habitat diversity (β = -2.52 ± 0.49 SE, *t* = -5.17, *p* < 0.001), indicating that the relationship between habitat diversity and the site-level biodiversity index depended on the amount of outdoor area available (Figure 8).

**Figure 8:**
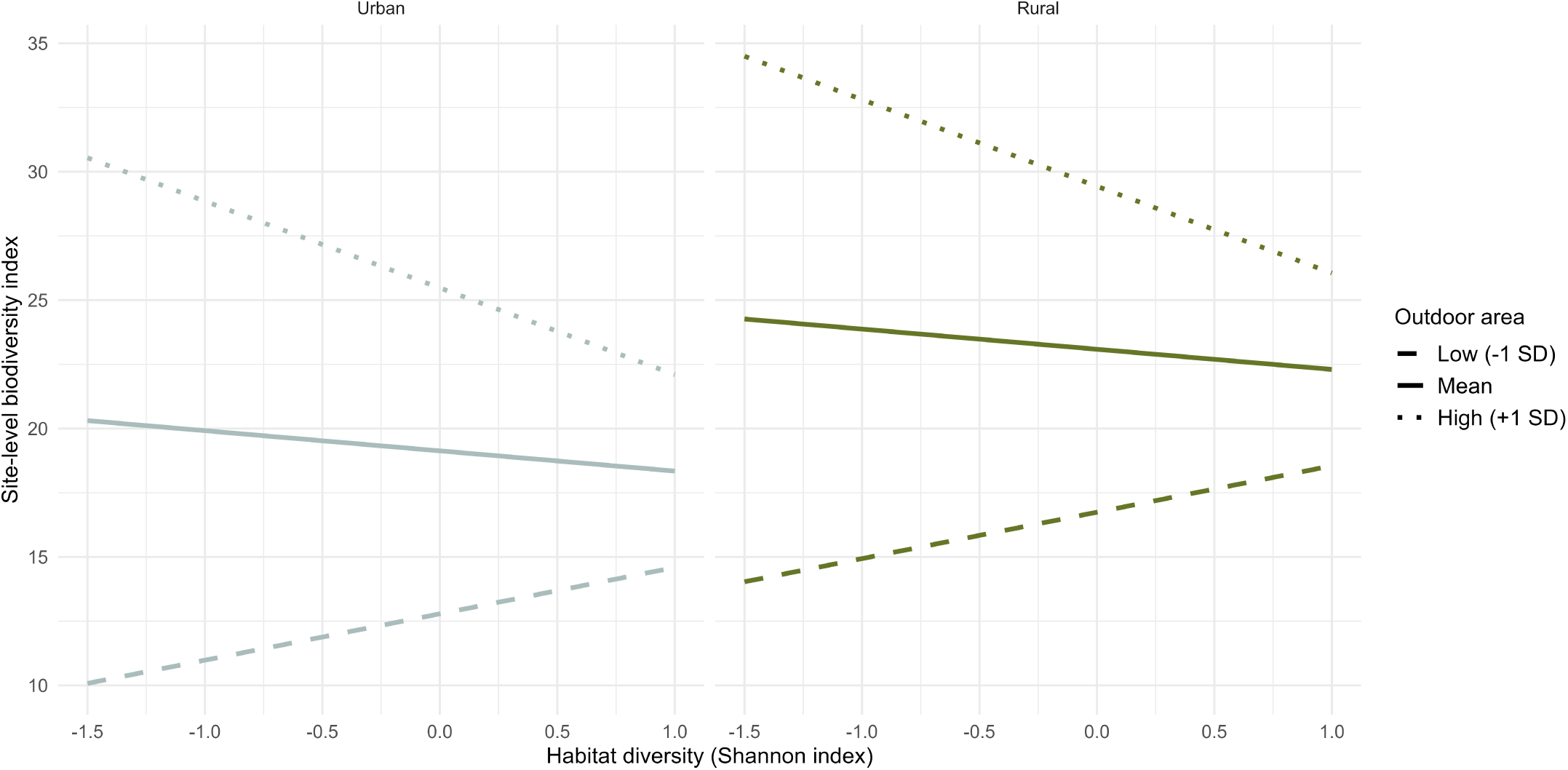
Predicted site-level biodiversity index across the observed range of habitat diversity for schools with low (−1 SD, dashed), mean (solid), and high (+1 SD, dotted) values of log-transformed outdoor area. Predictions were generated with number of habitat features mapped fixed at its mean value. Predictions are shown separately for urban and rural schools. Rural schools were predicted to have higher biodiversity index values overall, while the relationship between habitat diversity and biodiversity index varied with the amount of outdoor area available.

## 7 Discussion

### 7.1 The first national assessment

Despite their potential importance for biodiversity, school grounds remain relatively understudied, particularly at national scales. A key challenge has been the lack of comprehensive habitat data. The Nature Park programme demonstrates how citizen science can help overcome this challenge, generating habitat information from hundreds of educational settings that would be impractical to survey using conventional ecological approaches. By combining these data with existing habitat-richness relationships, we provide the first national assessment of habitat composition and biodiversity potential across school grounds in England, filling an important gap in the evidence base.

School grounds contained a diverse mixture of habitats and wildlife-friendly features, although their composition and extent varied substantially among sites. Green habitats occupied a median of 83.47% of mapped site area, but this concealed considerable heterogeneity, ranging from sites dominated by hard surfaces to those comprising almost entirely green habitat. This finding is consistent with previous studies of school grounds, which have highlighted considerable heterogeneity in the quantity and quality of greenspace available to learners (Howlett and Turner, 2023). Similar patterns were also observed by Harvey, Gange and Harvey (2020), who surveyed school grounds across the United Kingdom and reported broadly comparable provision of habitats and wildlife-friendly features, including similar proportions of sites containing trees, meadows and bird feeding stations. However, our study identified fewer ponds and a greater proportion of land allocated to playing fields and lawns. These differences may partly reflect methodological variation. Whereas Harvey, Gange and Harvey (2020) relied on participant survey responses to record the presence of habitat features, the Nature Park dataset was derived from mapped habitat extent, allowing habitat composition to be quantified spatially. Differences in the type of participants may also have contributed. Schools participating in the Nature Park programme were not recruited specifically because of an existing interest in biodiversity or outdoor learning, whereas studies based on voluntary survey responses may be more likely to attract schools already engaged with nature-focused activities. The Nature Park programme has also benefited from Department for Education endorsement, targeted recruitment strategies and a grants scheme, supporting participation across a wide range of educational settings, including those in socioeconomically deprived areas. Participating schools broadly reflect national patterns in indicators such as pupil premium eligibility and free school meal provision, with particularly strong uptake in more deprived areas. Consequently, the Nature Park dataset may offer a more representative picture of habitat provision across educational settings in England, although some participation bias may remain.

### 7.2 The influence of outdoor area on biodiversity potential

Our analyses identified outdoor area as the strongest predictor of modelled biodiversity potential within educational settings, accounting for the vast majority of explained variation in biodiversity index values. This relationship partly reflects the influence of habitat area incorporated into the modelling approach. Larger sites contained a greater diversity of habitats and significantly higher modelled biodiversity index values, consistent with evidence that habitat area is a major predictor of biodiversity in urban landscapes (Beninde, Veith and Hochkirch, 2015; Ma *et al*., 2023). These findings reinforce the importance of retaining outdoor area within educational estates and caution against reductions in site area through development. However, habitat diversity remained an important component of biodiversity potential through its interaction with outdoor area, indicating that the capacity of educational settings to support biodiversity may depend not only on the amount of outdoor area available but also on the diversity of habitats it contains. With educational settings expected to develop Climate Action Plans that include actions to enhance biodiversity (Department for Education, 2023), alongside growing interest in greening school grounds, identifying habitats that offer relatively high biodiversity potential within a small spatial footprint is particularly valuable. Such information can help schools with limited outdoor area prioritise habitat enhancements that maximise biodiversity potential within the area available.

### 7.3 Site context

Differences were also identified between site contexts. Although rural sites were, on average, smaller than urban sites, they had higher habitat diversity and modelled biodiversity index values. This may reflect differences in habitat composition, with rural schools containing a greater proportion of habitat types associated with higher predicted taxon richness, despite having less outdoor area overall. Future work could explore the relative importance of habitat composition, while also incorporating measures of landscape context to determine whether factors beyond the school grounds themselves contribute to these patterns.

### 7.4 The influence of outdoor area on habitat diversity

We also identified an interaction between habitat diversity and outdoor area, indicating that the effect of habitat diversity depended on the amount of outdoor area available. Habitat diversity was positively associated with biodiversity potential in sites with relatively little outdoor area, suggesting that increasing habitat heterogeneity may be particularly beneficial where opportunities to expand habitat area are limited. In contrast, the association weakened and became negative at average and larger levels of outdoor area. One possible explanation is that larger sites can achieve relatively high biodiversity potential through extensive areas of a small number of species-rich habitats, whereas smaller sites may rely more heavily on habitat heterogeneity. These findings suggest that strategies to enhance biodiversity within educational settings may need to differ according to available space, with habitat diversification potentially offering the greatest gains in more space-constrained sites.

The relative contribution of individual habitat types to biodiversity potential provides useful insights for site management. Habitats such as trees and woodland, orchards, bushes and meadows were associated with particularly high predicted richness, suggesting that these features may offer substantial biodiversity value within educational settings. In contrast, lower predicted richness was associated with habitats such as evergreen woodland and green roofs. These findings broadly align with expectations that structurally diverse habitats support a wider range of ecological niches and resources.

Intensively managed lawns and playing fields are a considered a major constraint to increasing biodiversity in urban landscapes (Aronson *et al*., 2017) so the high taxon richness estimated in our study is surprising. Their contribution largely reflects the extensive area occupied by these habitats across many educational settings and the area-weighted mean used to derive the site-level biodiversity index. While larger habitat patches are generally expected to support more species, the current index assumes a common species-density relationship across habitat polygons, despite evidence that species-area relationships vary among communities (Matthews *et al*., 2019). Additionally, pasture habitats within the PREDICTS database may not provide an ideal ecological analogue for school playing fields and lawns. Consequently, biodiversity estimates for these habitats should be interpreted cautiously, and future analyses could benefit from habitat-specific scaling functions and more representative biodiversity data where available.

One notable finding was the relatively low predicted richness associated with green roofs. Given increasing interest in green roofs as a nature-based solution within educational settings, this result warrants further investigation. In the present study, richness estimates for green roofs were derived from a single Canadian source (Phillips, Knapp and Purvis, 2017) and may therefore be less robust than estimates for other habitat types. More broadly, biodiversity estimates for some habitat types and wildlife-friendly features remain constrained by limited empirical evidence, requiring the use of conservative assumptions that may not fully capture their biodiversity potential. Additional studies quantifying biodiversity associated with green roofs, wetlands and other underrepresented habitats would improve confidence in these estimates and strengthen future biodiversity assessments of educational settings.

Other commonly implemented habitat improvements, including raised beds, food growing areas, climbing plants and living walls, also fell below the fitted relationship, suggesting relatively low predicted biodiversity lower predicted species richness than expected for their area. This is particularly relevant given their popularity among schools, potentially reflecting constraints on available space and management capacity. Raised beds, flower beds and food growing areas account for almost half (49%) of all area-based nature interventions mapped through the Nature Park to date, while climbing plants and living walls account for 37% of mapped linear interventions (National Education Nature Park, 2026). In contrast, orchards and bushes supported higher predicted richness relative to their area, despite occupying similarly small areas on average. These findings highlight the importance of habitat selection when planning small-scale improvements, particularly for schools with limited outdoor area, where prioritising habitats with higher predicted richness for their area may offer greater biodiversity benefits.

### 7.5 Limitations and future analyses

These findings should be interpreted cautiously, as the biodiversity index represents modelled biodiversity potential rather than observed biodiversity. The analyses are exploratory, examining patterns and relationships in model-derived estimates, some of which reflect assumptions inherent in the modelling approach. The models it cannot fully capture variation arising from habitat condition, management, ecological connectivity or local environmental context. Several opportunities also exist to refine the index. Future analyses could incorporate habitat-specific species-area relationships where sufficient empirical evidence is available and expand biodiversity estimates for currently underrepresented habitats, including wetlands. The growing structured citizen science surveys studying specific taxa and habitats, including a Flower-Insect Timed Count (Roy *et al*., 2016) adapted for young audiences being collected through the Nature Park programme provide a valuable opportunity to evaluate and calibrate predictions against observed biodiversity within educational settings. As these datasets expand, they may enable more robust estimates of biodiversity potential and improve understanding of how habitat characteristics translate into realised biodiversity outcomes.

Additional uncertainty arises from the habitat mapping process itself. Although the Nature Park platform provides a standardised approach to habitat mapping, only limited assessment of mapping accuracy has been undertaken, and the extent to which mapped features correspond to conditions on the ground remains uncertain. Estimates of the area occupied by point and linear features are also subject to uncertainty, as their dimensions must be approximated from standardised assumptions. These limitations may influence estimates of habitat extent and associated biodiversity potential.

Future analyses could also examine gamma diversity across educational sites, providing a more comprehensive assessment of how habitat diversity contributes to biodiversity potential. Sites containing a greater variety of habitat types and features may support higher gamma diversity, as different habitats can provide resources and conditions for distinct species assemblages. Accounting for species overlap between habitats, which is not considered in the current approach, could help clarify the contribution of habitat heterogeneity to site-level biodiversity potential. Other research opportunities include expanding the use of field surveys to verify habitat classifications and comparing mapped habitats with remote-sensing or satellite-derived land-cover products. Emerging machine-learning approaches may further improve habitat classification, automate quality assessment and enhance the scalability of biodiversity monitoring across educational settings.

## 8 Conclusion

Collectively, these findings demonstrate the value of educational settings as components of England’s green infrastructure and highlight the potential of large-scale citizen science to generate evidence for biodiversity monitoring and decision-making. As biodiversity and habitat datasets continue to grow through the Nature Park programme, school grounds may provide an increasingly important opportunity to understand and enhance biodiversity at national scales.

## 9 Author contributions

- **Conceptualization:** L.D.R., V.J.B.
- **Data Curation:** V.J.B.
- **Formal Analysis:** V.J.B.
- **Funding Acquisition:** L.D.R.
- **Investigation:** V.J.B.
- **Methodology:** V.J.B., A.P.
- **Project Administration:** L.D.R.
- **Resources:**
- **Software:** V.J.B.
- **Supervision:** L.D.R.
- **Validation:** V.J.B.
- **Visualization:** V.J.B.
- Writing – Original Draft Preparation: V.J.B.
- **Writing – Review & Editing:** V.J.B., L.D.R., A.P., M.J.O.P, G.S, A.V.

## 10 Appendices

Appendix A - Tables A1 to A7.

Appendix B - list of participating settings.

## 11 Acknowledgements

We thank the 425 participants in the Nature Park whose contributions of habitat data made this analysis possible; a full list of participants is provided in Appendix B. We thank Sara Contu (S.C.) for her assistance in matching Nature Park habitat types to PREDICTS land-use classes and Adriana de Palma for helpful comments on the manuscript. We are also grateful to Nature Park staff and partner organisations for their support, particularly Jade Gunnell and Thomas R Lawrence for the creation and development of the habitat mapping resources and digital tools, and Claire Narraway for her valuable comments on the manuscript. We thank Esri UK for the development of the digital tools.

## 14 Data accessibility statement

Nature Park habitat mapping data are publicly available via the Nature Park Data Portal (National Education Nature Park, 2026). PREDICTS data were obtained from the PREDICTS database (Hudson *et al*., 2023). Building footprint data were obtained from Ordnance Survey (Ordnance Survey, 2026), and Rural Urban Classification data were obtained from the Office for National Statistics (Office for National Statistics, 2026). Tree canopy data were obtained from the Bluesky National Tree Map™ (Bluesky International Ltd., 2021). Nature Park habitat mapping data are available under the Creative Commons CC0 1.0 Universal Public Domain Dedication, while Ordnance Survey and Office for National Statistics data are available under the Open Government Licence v3.0 (UK Government, 2026b). Access to the Bluesky National Tree Map™ is subject to the provider’s licensing terms.

The code and processed datasets used in this study will be available in the NHM Data Portal once accepted for publication, they can currently be accessed at: https://github.com/vjburton/naturepark-paper. The repository includes the analytical workflows, processed Nature Park habitat data, biodiversity estimates and supporting materials required to reproduce the analyses presented here.

---

**Table A1:** Habitat classification scheme and definitions used in this study, showing the mapping between habitat groups and types in the National Education Nature Park programme, equivalent UKHab categories and Urban Greening Factor (UGF) where applicable.

| Habitat group | Habitat type | Green/Grey | Definition | UKHab category | Urban Greening Factor (UGF) |
|---|---|---|---|---|---|
| Fences and walls |  | Grey | Human-made boundary features. |  |  |
| Fences and walls | Metal fence | Grey | Built linear boundary feature, made from metal. Includes trellis and pergola. | u1e Built linear features |  |
| Fences and walls | Wall | Grey | Built linear boundary feature, made from brick or stone (excludes building walls). | u1e Built linear features |  |
| Fences and walls | Wooden fence | Grey | Built linear boundary feature, made from wood. Includes trellis and pergola. | u1e Built linear features |  |
| Flower gardens |  | Green | Regularly or recently cultivated areas of herbaceous plants. |  |  |
| Flower gardens | Flower bed | Green | Regularly or recently cultivated areas of herbaceous plants grown directly into the ground. | 230 Garden | Flower-rich herbaceous and perennial planting |
| Flower gardens | Plants in a pot | Green | Regularly or recently cultivated areas of herbaceous plants grown in containers and planters. |  |  |
| Flower gardens | Raised beds | Green | Regularly or recently cultivated areas of herbaceous plants grown in raised beds. | 230 Garden | Flower-rich herbaceous and perennial planting |
| Flower gardens | Rock garden | Green | Regularly or recently cultivated areas of herbaceous plants the structure of which is made from rocks and/or aggregate. | 230 Garden | Flower-rich herbaceous and perennial planting |
| Grass and wildflowers |  | Green | Any area of grass, or areas sown with wildflowers. |  |  |
| Grass and wildflowers | Meadow | Green | Flower-rich grasslands, grasses are present and abundant with more than nine species of native grass and herbs per m2. |  | Flower-rich herbaceous and perennial planting |
| Grass and wildflowers | Playing field or lawn | Green | Areas of grass, dominated by a few fast-growing grass species (less than nine species of grass and herbs per m2), including playing fields. | g4 modified grassland | Amenity grasslands including formal lawns |
| Habitat group | Habitat type | Green/Grey | Definition | UKHab category | Urban Greening Factor (UGF) |
| Grass and wildflowers | Wildflower patch | Green | Relatively small areas of land lacking grass species and purposefully seeded/ planted with wildflower mix, in order to promote biodiversity. Flowers may or may not be native wildflowers. |  |  |
| Green roofs and walls |  | Green | Green facades and modular living walls, and green roofs of all kinds. |  |  |
| Green roofs and walls | Climbing plants | Green | Partially or fully vegetated wall from ground based or container planted plants, including climbing plants (eg. Honeysuckle) or trained shrubs (eg. Pyracantha). | 1120 Green wall, 1121 Ground-based green wall | Green facades and modular living walls |
| Green roofs and walls | Green roof | Green | Roof vegetation on thick substrate (150 mm+) sometimes with irrigation and management, and accessible to people. Vegetation established either artificially by seeding or planting or naturally: perennials, grasses, small trees, rooftop farming. | 1112 Intensive green roof, 1111 Extensive green roof | Intensive green roof, extensive green roof, extensive biodiverse green roof. |
| Green roofs and walls | Living wall | Green | Partially or fully vegetated wall with plants growing in facade-bound substrate, sometimes with own irrigation system. | 1122 Facade-bound green wall | Green facades and modular living walls |
| Ground without plants |  | Grey | Any area of largely unvegetated ground, both natural and human-made. |  |  |
| Ground without plants | Bare soil | Grey | Any type of bare, largely unvegetated soil. | 73 Bare ground |  |
| Ground without plants | Non-natural impermeable surface | Grey | Ground cover surfaces made from human-made materials, through which water is unable to drain to the natural substrate below. | u1b Developed land sealed surface | Sealed paving (including concrete and asphalt) |
| Ground without plants | Non-natural permeable surface | Grey | Ground cover surfaces made from human-made materials, through which water can drain to the natural substrate below. | u1c Artificial unvegetated unsealed surface | Open aggregate and granular paving, partially sealed and semi-permeable paving. |
| Ground without plants | Rock | Grey | Areas of natural or artificially constructed rock. | s1 Inland rock |  |
| Ground without plants | Sand | Grey | Areas of sand that are largely unvegetated. | 73 Bare ground |  |
| Ground without plants | Small stones | Grey | Areas of aggregate and chippings that are largely unvegetated. | 73 Bare ground | Open aggregate and granular paving |
| Ground without plants | Woodchip | Grey | Areas of wood chippings and mulch that are largely unvegetated. | 73 Bare ground |  |
| Hedges and bushes |  | Green | Any type of hedge, or areas of bushes or multibranched shrubs which are under 5 m tall. |  |  |
| Hedges and bushes | Bushes | Green | Patches of shrub less than 5 metres tall with more than 25% cover of ornamental and non-native shrub species. | 1160 Introduced shrub | Amenity shrub and ground cover planting. |
| Hedges and bushes | Heath | Green | Land with more than 25% cover of dwarf shrub species, less than 1.5 m tall that has a greater than 25% cover of plant species from the heath family (Ericaceae) or Dwarf gorse Ulex minor. | h1 dwarf shrub heath |  |
| Hedges and bushes | Hedge | Green | A boundary line of shrubs providing that at one point these were continuous. Hedgerows that do not consist predominantly (i.e. 80% or more cover) of at least one woody UK native species. | h2b Other hedgerows | Mixed hedge planting (including linear planting of mature shrubs) |
| Hedges and bushes | Scrub | Green | Patches of shrub less than 5 metres tall with more than 25% cover of native shrub species. These are non-woodland habitats, and include bramble scrub. | h Heathland and scrub |  |
| Hedges and bushes | Wildlife hedge | Green | A boundary line of shrubs providing that at one point these were continuous. Hedgerows consisting predominantly (i.e. 80% or more cover) of at least one woody native UK species. | h2a Hedgerow (priority habitat) | Native hedgerow planting |
| Tall wild patches |  | Green | Stands of tall perennial or biennial dicotyledons, such as Rosebay willowherb, Nettles, Hogweed and Japanese Knotweed. |  |  |
| Tall wild patches | Tall wild plants | Green | Stands of tall perennial or biennial dicotyledons, such as Rosebay Willowherb, Nettles, Hogweed and Japanese Knotweed. | 16 Tall herb |  |
| Trees |  | Green | Trees of any size, including single trees, lines and woodland. |  |  |
| Trees | Ancient grazing woodland | Green | Land with trees more than 5 m in height, with open habitat surrounding the trees. Mosaic habitat comprised of mature and veteran trees, dead and fallen wood and open pasture, which is grazed by herbivores. | 20 Wood-pasture and parkland |  |
| Trees | Broadleaved woodland | Green | Land with more than 25% canopy cover of trees, more than 5 metres in height, 80% or more of the trees are deciduous. | w1 Broadleaved, mixed and yew woodland |  |
| Trees | Evergreen woodland | Green | Land with more than 25% canopy cover of trees, more than 5 metres in height, 80% or more of the trees are coniferous. | w2 Coniferous woodland |  |
| Trees | Mixed woodland | Green | Land with more than 25% canopy cover of trees, more than 5 metres in height, both deciduous and coniferous trees are present, with neither making up more than 80% of the tree cover. | w1 Broadleaved, mixed and yew woodland |  |
| Trees | One tree | Green | Individual trees in fields, gardens and urban spaces, not meeting ”wood-pasture” or ”line of trees” definitions. |  | Inclusive of but not limited to - standard/semi-mature trees in tree pits |
| Trees | Trees in a line | Green | A line of trees at least 20 m in length with open habitat on each side. | w1g6 Line of trees |  |
| Vegetable and fruit trees |  | Green | Food growing, orchards and allotments |  |  |
| Vegetable and fruit trees | Food growing area | Green | Land used for cultivation of vegetables, fruit and herbs for community-based food growing. | 910 Allotments | Food growing, orchards and allotments |
| Vegetable and fruit trees | Orchard | Green | Areas populated with five or more open-grown fruit and nut bearing trees. | 920 Orchard | Food growing, orchards and allotments |
| Wet places |  | Blue | Any areas with water in them with at least two months of the year, both natural and human-made. |  |  |
| Wet places | Bucket pond | Blue | Small, artificial water body (e.g. in a container or bucket) designed to provide habitat for aquatic and semi-aquatic wildlife. |  |  |
| Wet places | Ditch | Blue | A permanent or seasonal artificial standing water feature less than 5 m wide and at least 20 times longer than its width. | 191 Ditch | Open swales and unplanted detention basins |
| Wet places | Lake | Blue | Permanent standing water bodies of at least 2 ha containing non-saline water with (semi)natural aquatic communities. | r1 Standing open water and canals | Wetlands and semi-natural open water |
| Wet places | Rain capture pool | Blue | Unvegetated sustainable drainage systems designed to manage water runoff, both for retention and detention. | 1190 Sustainable Urban Drainage Feature | Open swales and unplanted detention basins |
| Wet places | Rain garden | Blue | Shallow vegetated depression designed to capture and infiltrate rainwater runoff. |  |  |
| Wet places | Reedbed | Blue | Stands of the Common Reed (Phragmites australis), may be associated with ponds, rivers, ditches or SuDs. | f2e Reedbeds | Wetlands and semi-natural open water |
| Wet places | Stream | Blue | A natural flow of freshwater along a defined channel. | Rivers & Streams |  |
| Wet places | Water feature | Blue | Enclosed artificial standing water bodies containing non-saline water managed for aesthetic and recreational interest. Limited, if any, aquatic communities. Water may be treated. | Artificial lake or pond | Water features (unplanted and chlorinated) |
| Habitat group | Habitat type | Green/Grey | Definition | UKHab category | Urban Greening Factor (UGF) |
| Wet places | Wildlife pond | Blue | Permanent and seasonal standing water bodies of up to 2 ha in extent. | r1 Standing open water and canals | Wetlands and semi-natural open water |
| Wet places | Wildlife-friendly rain capture pool | Blue | Gently sloped feature designed to manage water runoff, filter pollutants, and increase rainwater infiltration, purposefully planted for wildlife or aesthetics. | 1191 Bioswale | Rain gardens and vegetated attenuation basins |
| Wildlife-friendly feature |  |  | Features installed to support wildlife or improve sustainability. |  |  |
| Wildlife-friendly feature | Bat box | Green | Constructed box or cavity feature designed to provide roosting habitat for bats. |  |  |
| Wildlife-friendly feature | Bee hive | Green | Constructed hive used for the management of domesticated Honeybee (Apis mellifera) colonies. |  |  |
| Wildlife-friendly feature | Beetle bucket | Green | Container (e.g. bucket) filled with wood or sawdust and buried in the ground, designed to provide habitat for wood-feeding invertebrates such as stag beetles. |  |  |
| Wildlife-friendly feature | Bird bath | Green | Shallow artificial water feature designed to provide drinking and bathing opportunities for birds. |  |  |
| Wildlife-friendly feature | Bird box | Green | Constructed box with an entrance hole designed to provide nesting habitat for birds. |  |  |
| Wildlife-friendly feature | Bird feeding station | Green | Artificial structure supporting one or more feeders or surfaces, used to provide food for birds. |  |  |
| Wildlife-friendly feature | Compost area | Green | Designated area containing decomposing organic material (e.g. plant waste or food scraps), typically managed for composting. |  |  |
| Wildlife-friendly feature | Hedgehog house | Green | Artificial shelter structure designed to provide nesting and resting habitat for Hedgehogs (Erinaceus europaeus). |  |  |
| Wildlife-friendly feature | Insect hotel | Green | Constructed structure containing tubes, holes, or cavities (e.g. bamboo, drilled wood) designed to provide nesting habitat for insects, particularly solitary bees. |  |  |
| Wildlife-friendly feature | Log pile | Green | Pile of logs, branches, or woody debris forming a discrete structural habitat feature. |  |  |
| Wildlife-friendly feature | Water butt | Grey | Container used to collect and store rainwater, typically from building roofs. |  |  |
| Wildlife-friendly feature | Wildlife stack | Green | Constructed structure comprising stacked materials such as wood, pallets, and other substrates, arranged to provide microhabitats for invertebrates and other organisms. |  |  |

**Table A2:** The habitat types, modelled taxon richness, and data source used to estimate biodiversity potential across the mapped habitats.

| Nature Park Habitat | Source | PREDICTS land use | PREDICTS use intensity | Taxon richness |
|---|---|---|---|---|
| Ancient grazing woodland | Modelled from PREDICTS | Secondary vegetation | All | 12.41 |
| Bare soil | Assumes a small value | NA | NA | 0.50 |
| Bat box | Assumes a negligible value | NA | NA | 0.10 |
| Bee hive | Assumes a small value | NA | NA | 0.50 |
| Beetle bucket | Assumes a negligible value | NA | NA | 0.10 |
| Bird bath | Assumes a negligible value | NA | NA | 0.10 |
| Bird box | Assumes a negligible value | NA | NA | 0.10 |
| Bird feeding station | Assumes a negligible value | NA | NA | 0.10 |
| Broadleaved woodland | Modelled from PREDICTS | Secondary vegetation | All | 12.41 |
| Bushes | Modelled from Phillips et al. 2017 | NA | Minimal, Light | 15.75 |
| Climbing plants | Modelled from Phillips et al. 2017 modelled based on Canadian study | NA | NA | 7.94 |
| Compost area | Assumes a small value | NA | NA | 0.50 |
| Evergreen woodland | Modelled from PREDICTS | Plantation | All | 12.14 |
| Fences and walls | Assumes a zero value | NA | NA | 0.00 |
| Flower bed | Modelled from PREDICTS | Urban | Light | 11.14 |
| Flower gardens | Modelled from PREDICTS | Urban | Light | 11.14 |
| Food growing area | Modelled from PREDICTS | Cropland (fruit and vegetables) | Minimal | 10.42 |
| Grass and wildflowers | Mean of all in parent habitat group | NA | NA | 12.79 |
| Green roof | Modelled from Phillips et al. 2017 modelled based on Canadian study | NA | NA | 7.94 |
| Green roofs and walls | Modelled from Phillips et al. 2017 modelled based on Canadian study | NA | NA | 7.94 |
| Ground without plants | Mean of all in parent habitat group | NA | NA | 0.13 |
| Heath | Modelled from PREDICTS | Young secondary vegetation | Minimal, Light | 12.34 |
| Hedge | Modelled from Phillips et al. 2017 | NA | NA | 11.46 |
| Hedgehog house | Assumes a negligible value | NA | NA | 0.10 |
| Hedges and bushes | Mean of all in parent habitat group | NA | NA | 12.99 |
| Insect hotel | Assumes a small value | NA | NA | 0.50 |
| Living wall | Modelled from Phillips et al. 2017 modelled based on Canadian study | NA | NA | 7.94 |
| Log pile | Assumes a small value | NA | NA | 0.50 |
| Meadow | Modelled from PREDICTS | Pasture | Minimal, Light | 13.96 |
| Metal fence | Assumes a zero value | NA | NA | 0.00 |
| Mixed woodland | Modelled from PREDICTS | Secondary & plantation | All | 12.27 |
| Non-natural impermeable surface | Assumes a zero value | NA | NA | 0.00 |
| Non-natural permeable surface | Assumes a zero value | NA | NA | 0.00 |
| One tree | Modelled from PREDICTS | Secondary & plantation | All | 12.27 |
| Orchard | Modelled from PREDICTS | Perennial crops | Minimal | 14.65 |
| Plants in a pot | Modelled from PREDICTS | Urban | Light | 11.14 |
| Playing field or lawn | Modelled from PREDICTS | Managed pasture | Intense | 13.27 |
| Raised beds | Modelled from PREDICTS | Urban | Light | 11.14 |
| Rock | Assumes a negligible value | NA | NA | 0.10 |
| Rock garden | Modelled from PREDICTS | Urban | Light | 11.14 |
| Sand | Assumes a negligible value | NA | NA | 0.10 |
| Scrub | Modelled from PREDICTS | Young secondary vegetation | Minimal, Light | 12.34 |
| Small stones | Assumes a negligible value | NA | NA | 0.10 |
| Tall wild patches | Modelled from PREDICTS | Young secondary vegetation | Minimal, Light | 12.34 |
| Tall wild plants | Modelled from PREDICTS | Young secondary vegetation | Minimal, Light | 12.34 |
| Trees | Mean of all in parent habitat group | NA | NA | 12.30 |
| Trees in a line | Modelled from PREDICTS | Secondary & Timber | All | 12.27 |
| Vegetable and fruit trees | Mean of all in parent habitat group | NA | NA | 12.54 |
| Wall | Assumes a zero value | NA | NA | 0.00 |
| Water butt | Assumes a zero value | NA | NA | 0.00 |
| Wildflower patch | Modelled from PREDICTS | Urban | Light | 11.14 |
| Wildlife hedge | Modelled from Phillips et al. 2017 | NA | NA | 13.06 |
| Wildlife stack | Assumes a small value | NA | NA | 0.50 |
| Woodchip | Assumes a negligible value | NA | NA | 0.10 |
| Wooden fence | Assumes a zero value | NA | NA | 0.00 |

**Table A3:** The PREDICTS sources used to derive biodiversity coefficients, including the number of studies, sites, samples, distinct taxa, and orders represented.

| Reference | Number of studies | Number of sites | Major taxonomic groups sampled |
|---|---|---|---|
| Aguilera, et al., 2019 | 1 | 20 | Lepidoptera |
| Albertos, et al., 2005 | 1 | 244 | Leucodontales |
| Albrecht, et al., 2010 | 2 | 202 | Hymenoptera |
| Albrecht, et al., 2013 | 1 | 14 | Sapindales |
| Alignier, et al., 2013 | 1 | 29 | Sapindales |
| Arroyo, et al., 2005 | 1 | 20 | Sarcoptiformes |
| Baeten, et al., 2010 | 1 | 71 | Sapindales |
| Baeten, et al., 2010 | 1 | 78 | Dipsacales |
| Barrico, et al., 2012 | 3 | 108 | Malpighiales, Myrtales, Rosales |
| Bates, et al., 2011 | 1 | 23 | Hymenoptera |
| Berg, et al., 2011 | 1 | 95 | Lepidoptera |
| Billeter, et al., 2008 | 18 | 831 | Araneae, Coleoptera, Hymenoptera |
| Blake, et al., 2011 | 2 | 6 | Hymenoptera |
| Blasi, et al., 2013 | 1 | 12 | Arachnida |
| Borges, et al., 2006 | 1 | 40 | Lithobiomorpha |
| Brito, et al., 2012 | 1 | 1 | Glomerales |
| Brunet, et al., 2011 | 1 | 48 | Pinales |
| Burton, et al., 2013 | 3 | 179 | Coleoptera, Crassiclitellata, Sapindales |
| Burton, et al., 2015 | 1 | 33 | Coleoptera |
| Burton, et al., 2020 | 5 | 536 | Coleoptera, Rosales |
| Buscardo, et al., 2008 | 1 | 24 | Sapindales |
| Calviño-Cancela, et al., 2012 | 2 | 50 | Ericales, Poales |
| Carpenter, et al., 2012 | 1 | 27 | Crassiclitellata |
| Carpenter, et al., 2012 | 8 | 113 | Coleoptera, Crassiclitellata, Fagales |
| Castro, et al., 2010 | 1 | 9 | Poales |
| Ceplová, et al., 2017 | 1 | 47 | Pinales |
| Chauvat, et al., 2007 | 1 | 86 | Collembola |
| Connop, et al., 2011 | 1 | 5 | Hymenoptera |
| D’Aniello, et al., 2011 | 1 | 2 | Lepidoptera |
| da Silva, et al., 2019 | 2 | 78 | Accipitriformes |
| Darvill, et al., 2004 | 1 | 17 | Hymenoptera |
| De Smedt, et al., 2011 | 1 | 6 | Chordeumatida |
| Diekötter, et al., 2006 | 1 | 115 | Hymenoptera |
| Dobrosavljevic, et al., 2020 | 1 | 2 | Coleoptera |
| Dobrosavljevic, et al., 2023 | 1 | 15 | Diptera |
| Dumont, et al., 2009 | 2 | 72 | Asterales, Orthoptera |
| Earthworm Society of Britain (ESB), et al., 2015 | 1 | 61 | Crassiclitellata |
| Edenius, et al., 2011 | 1 | 30 | Passeriformes |
| Eggleton, et al., 2005 | 5 | 31 | Araneae, Coleoptera, Crassiclitellata |
| Elek, et al., 2007 | 1 | 3 | Coleoptera |
| Farrell, et al., 2011 | 1 | 5 | Poales |
| Fleurance, et al., 2016 | 8 | 48 | Araneae, Coleoptera, Orthoptera |
| Fowler, et al., 2014 | 1 | 36 | Hymenoptera |
| Franzén, et al., 2008 | 1 | 16 | Lepidoptera |
| Gaublomme, et al., 2008 | 1 | 13 | Coleoptera |
| Giordani, et al., 2010 | 2 | 130 | Acarosporales, Pyrenulales |
| Giordani, et al., 2012 | 1 | 127 | Pyrenulales |
| Giordano, et al., 2004 | 1 | 20 | Hypnales |
| Goulson, et al., 2010 | 1 | 14 | Hymenoptera |
| Guariento, et al., 2023 | 1 | 22 | Lepidoptera |
| Hanley, et al., 2005 | 1 | 6 | Hymenoptera |
| Hanley, et al., 2011 | 1 | 8 | Lepidoptera |
| Hanley, et al., 2011 | 1 | 34 | Hymenoptera |
| Hastedt, et al., 2023 | 1 | 363 | Accipitriformes |
| Helden, et al., 2004 | 3 | 54 | Equisetales, Hemiptera |
| Holzschuh, et al., 2011 | 1 | 67 | Hymenoptera |
| Hylander, et al., 2004 | 1 | 39 | Gastropoda |
| Hylander, et al., 2012 | 1 | 35 | Hypnales |
| Ims, et al., 2012 | 1 | 21 | Passeriformes |
| Irwin, et al., 2013 | 1 | 60 | Passeriformes |
| Jones, et al., 2013 | 1 | 110 | Crassiclitellata |
| Jones, et al., 2013 | 2 | 1058 | Crassiclitellata |
| Jones, et al., 2014 | 2 | 12 | Crassiclitellata |
| Jonsell, et al., 2012 | 1 | 27 | Coleoptera |
| Kappes, et al., 2012 | 1 | 34 | Gastropoda |
| Kati, et al., 2012 | 3 | 30 | Lepidoptera, Orthoptera, Poales |
| Klein, et al., 2020 | 1 | 56 | Orthoptera |
| Kohler, et al., 2008 | 4 | 19 | Diptera, Hymenoptera |
| Koivula, et al., 2004 | 1 | 16 | Coleoptera |
| Kolb, et al., 2004 | 1 | 145 | Dipsacales |
| Krauss, et al., 2003 | 1 | 31 | Lepidoptera |
| Krauss, et al., 2004 | 1 | 31 | Asparagales |
| Krauss, et al., 2010 | 4 | 119 | Lepidoptera, Sapindales |
| Kruess, et al., 2002 | 3 | 52 | Hymenoptera, Lepidoptera |
| Lacasella, et al., 2015 | 1 | 108 | Coleoptera |
| Lange, et al., 2011 | 1 | 48 | Amphipoda |
| Leighton-Goodall, et al., 2012 | 1 | 5 | Geophilomorpha |
| Littlewood, et al., 2008 | 1 | 152 | Lepidoptera |
| Littlewood, et al., 2012 | 2 | 187 | Hemiptera |
| Lucas-Borja, et al., 2011 | 1 | 5 | Rosales |
| Marshall, et al., 2006 | 2 | 84 | Hymenoptera |
| Medina, et al., 2010 | 1 | 125 | Leucodontales |
| Meijer, et al., 2011 | 1 | 152 | Araneae |
| Meyer, et al., 2007 | 2 | 30 | Hymenoptera |
| Meyer, et al., 2009 | 1 | 32 | Hymenoptera |
| Mico, et al., 2013 | 1 | 5 | Coleoptera |
| Moreno-Mateos, et al., 2011 | 1 | 195 | Strigiformes |
| Morgado, et al., 2020 | 1 | 191 | Passeriformes |
| Mudri-Stojnic, et al., 2012 | 1 | 16 | Hymenoptera |
| Mulder, et al., 2011 | 4 | 1960 | Crassiclitellata, Desmodorida, Enchytraeida, Sarcoptiformes |
| Noreika, et al., 2012 | 1 | 24 | Coleoptera |
| Norieka, et al., 2009 | 2 | 10 | Coleoptera |
| Numa, et al., 2012 | 1 | 23 | Coleoptera |
| Öckinger, et al., 2007 | 1 | 36 | Hymenoptera |
| Oertli, et al., 2005 | 1 | 7 | Hymenoptera |
| Osgathorpe, et al., 2012 | 2 | 45 | Hymenoptera |
| Palomino, et al., 2006 | 1 | 317 | Accipitriformes |
| Papastefanou, et al., 2015 | 1 | 9 | Geophilomorpha |
| Perrin, et al., 2020 | 2 | 14 | Coleoptera |
| Ponge, et al., 2015 | 1 | 5 | Coleoptera |
| Power, et al., 2011 | 2 | 40 | Hymenoptera, Ranunculales |
| Power, et al., 2012 | 1 | 20 | Poales |
| Proença, et al., 2010 | 2 | 18 | Aquifoliales, Passeriformes |
| Provost, et al., 2017 | 1 | 180 | Orthoptera |
| Quaranta, et al., 2004 | 1 | 2 | Hymenoptera |
| Redpath, et al., 2010 | 1 | 11 | Hymenoptera |
| Rey-Benayas, et al., 2010 | 1 | 206 | Passeriformes |
| Rowe, et al., 2011 | 2 | 8 | Poales |
| Samnegård, et al., 2011 | 1 | 9 | Hymenoptera |
| Santana, et al., 2012 | 1 | 48 | Passeriformes |
| Schüepp, et al., 2011 | 1 | 30 | Hymenoptera |
| Smith, et al., 2006 | 2 | 8 | Crassiclitellata |
| Smith, et al., 2008 | 1 | 2 | Crassiclitellata |
| Smith, et al., 2008 | 1 | 2 | Crassiclitellata |
| Ström, et al., 2009 | 2 | 26 | Stylommatophora |
| Taboada, et al., 2006 | 1 | 18 | Coleoptera |
| Theodosiou, et al., 2023 | 1 | 7 | Proteales |
| Tonelli, et al., 2018 | 1 | 5 | Coleoptera |
| Torre, et al., 2014 | 1 | 77 | Stylommatophora |
| Vanbergen, et al., 2005 | 1 | 6 | Coleoptera |
| Verboven, et al., 2012 | 1 | 9 | Hymenoptera |
| Verdasca, et al., 2012 | 1 | 45 | Lepidoptera |
| Weiner, et al., 2011 | 2 | 58 | Asterales, Hymenoptera |
| Weller, et al., 2004 | 1 | 8 | Coleoptera |
| Williams, et al., 2009 | 2 | 46 | Asterales, Diptera |
| Woodcock, et al., 2007 | 1 | 84 | Araneae |
| Zaitsev, et al., 2002 | 1 | 4 | Sarcoptiformes |
| Zaitsev, et al., 2006 | 1 | 86 | Sarcoptiformes |

**Table A4:**
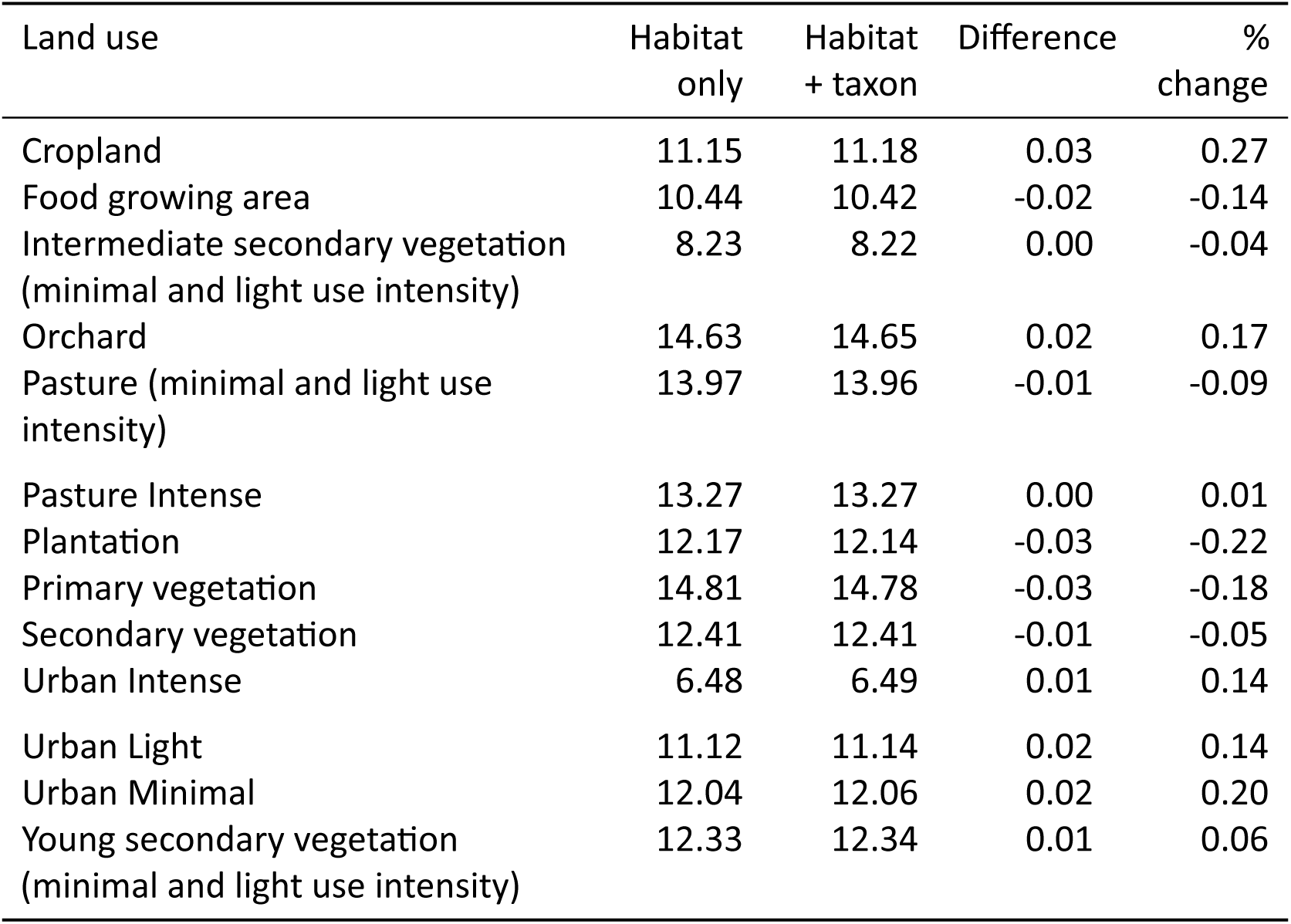
PREDICTS land use taxon richness estimates from models fitted with habitat only and with habitat plus major taxonomic group. Percentage changes in estimated richness were less than 1% across all habitat groups. Land uses include all use intensities unless otherwise specified; see Table A3 for details of the PREDICTS sources used to derive these estimates and Table A1 for details of the habitat types and their corresponding Nature Park habitat groups.

**Table A5:** Corresponding habitat categories from the PREDICTS database and Phillips et al. (2017) used to calibrate species richness estimates.

| PREDICTS | Phillips et al. 2017 |
|---|---|
| Secondary vegetation | Broadleaved woodland |
| Young secondary vegetation (minimal/light intensity) | Acid grassland |
| Pasture (minimal/light intensity) | Neutral and chalk grassland (combined) |
| Pasture (intensive) | Amenity grassland/turf |

**Table A6:**
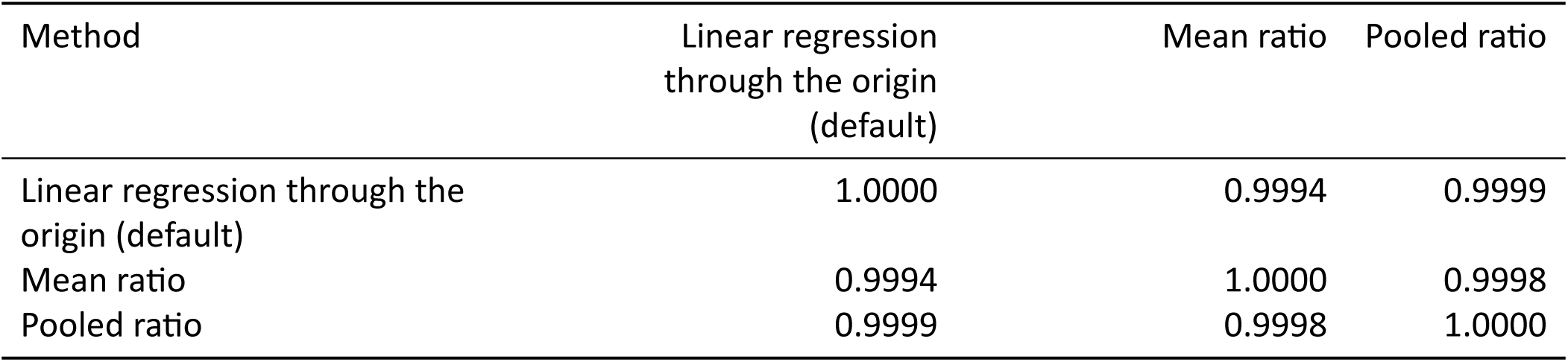
Correlation matrix of the site-level biodiversity index calculated using three different scaling methods between PREDICTS and Phillips et al. (2017) biodiversity data. The site-level biodiversity index was calculated using the weighted mean of polygon taxon density, with weights based on the proportion of total mapped area occupied by each habitat type. The weighted mean was calculated using three different scaling methods: (1) linear regression through the origin (default), (2) mean ratio, and (3) pooled ratio. Correlations were calculated using complete observations only.

**Table A7:**
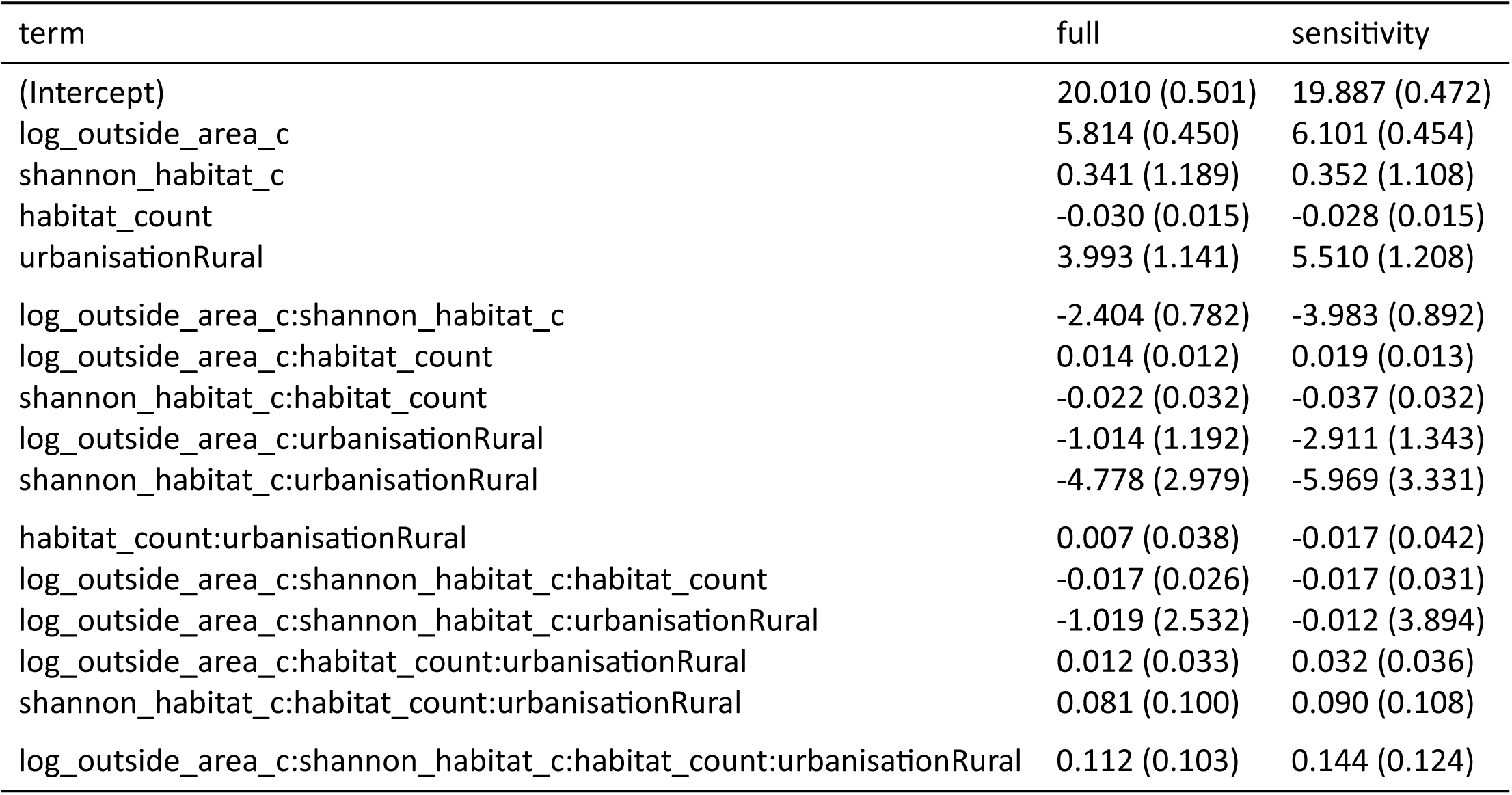
Sensitivity analysis comparing parameter estimates from the full biodiversity index model and a model excluding influential mapped sites identified using Cook’s distance.

| term | full | sensitivity |
|---|---|---|
| (Intercept) | 20.010 (0.501) | 19.887 (0.472) |
| log_outside_area_c | 5.814 (0.450) | 6.101 (0.454) |
| shannon_habitat_c | 0.341 (1.189) | 0.352 (1.108) |
| habitat_count | -0.030 (0.015) | -0.028 (0.015) |
| urbanisationRural | 3.993 (1.141) | 5.510 (1.208) |
| log_outside_area_c:shannon_habitat_c | -2.404 (0.782) | -3.983 (0.892) |
| log_outside_area_c:habitat_count | 0.014 (0.012) | 0.019 (0.013) |
| shannon_habitat_c:habitat_count | -0.022 (0.032) | -0.037 (0.032) |
| log_outside_area_c:urbanisationRural | -1.014 (1.192) | -2.911 (1.343) |
| shannon_habitat_c:urbanisationRural | -4.778 (2.979) | -5.969 (3.331) |
| habitat_count:urbanisationRural | 0.007 (0.038) | -0.017 (0.042) |
| log_outside_area_c:shannon_habitat_c:habitat_count | -0.017 (0.026) | -0.017 (0.031) |
| log_outside_area_c:shannon_habitat_c:urbanisationRural | -1.019 (2.532) | -0.012 (3.894) |
| log_outside_area_c:habitat_count:urbanisationRural | 0.012 (0.033) | 0.032 (0.036) |
| shannon_habitat_c:habitat_count:urbanisationRural | 0.081 (0.100) | 0.090 (0.108) |
| log_outside_area_c:shannon_habitat_c:habitat_count:urbanisationRural | 0.112 (0.103) | 0.144 (0.124) |

The authors thank following for their participation:

**Table B1.**
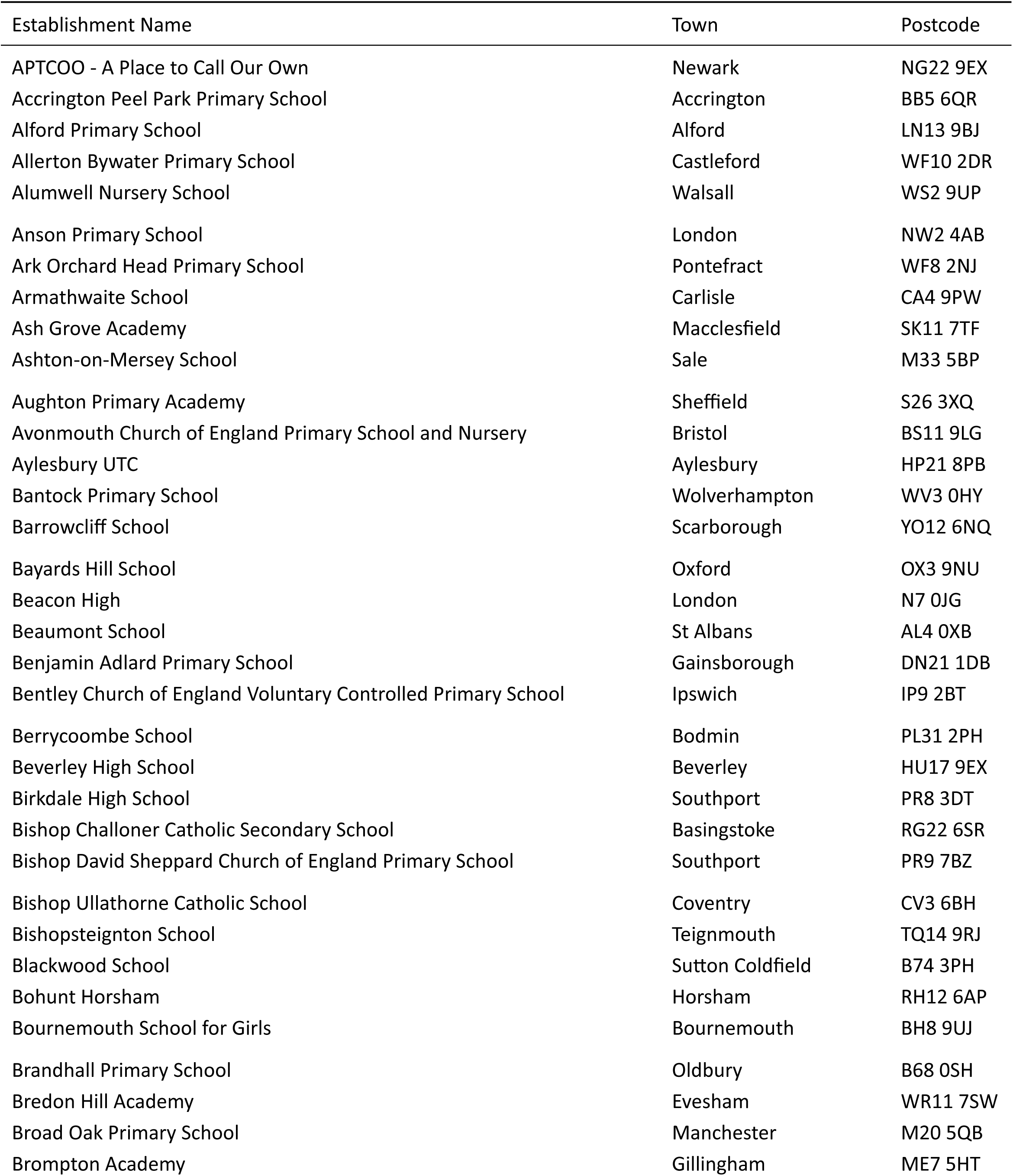
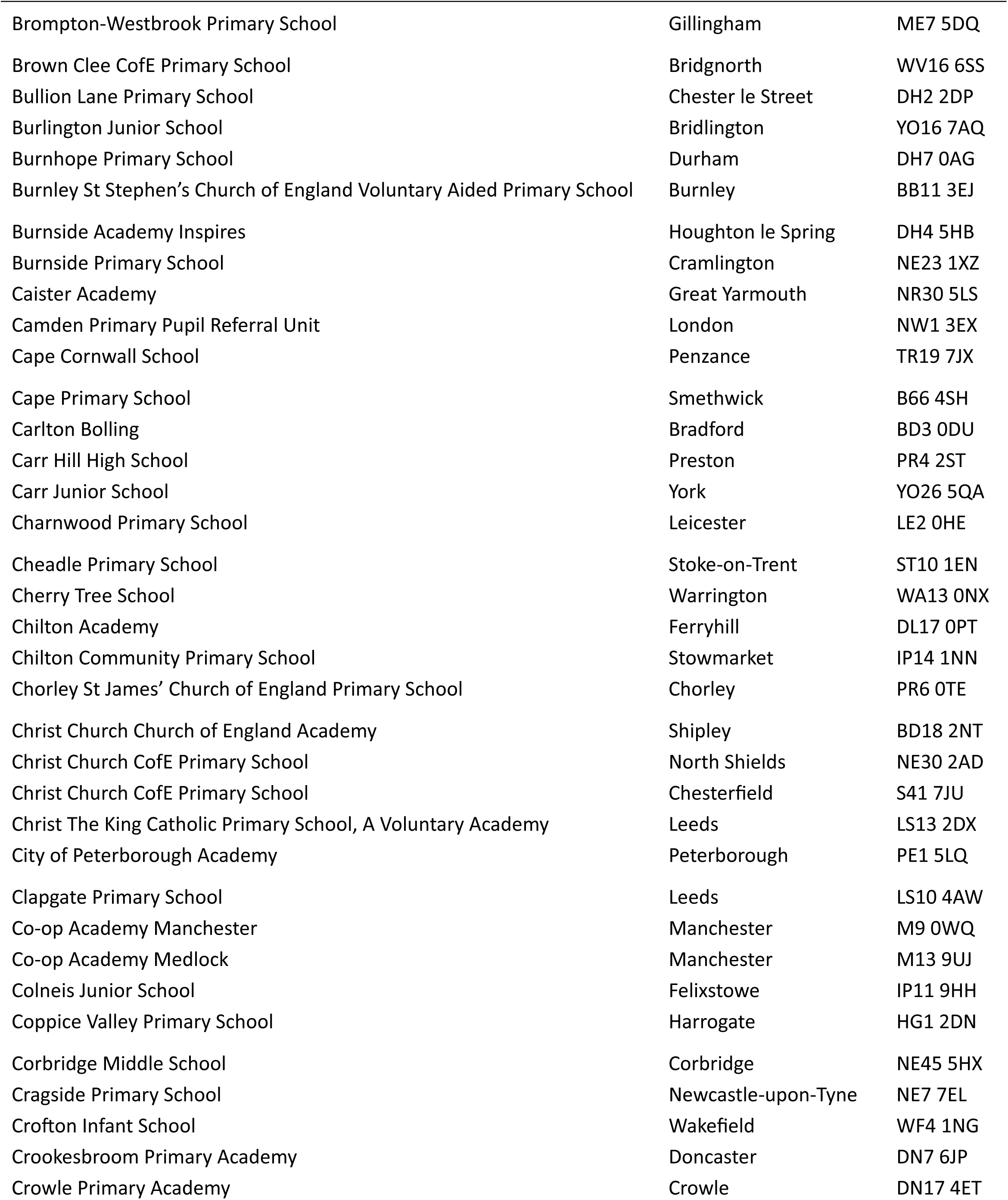
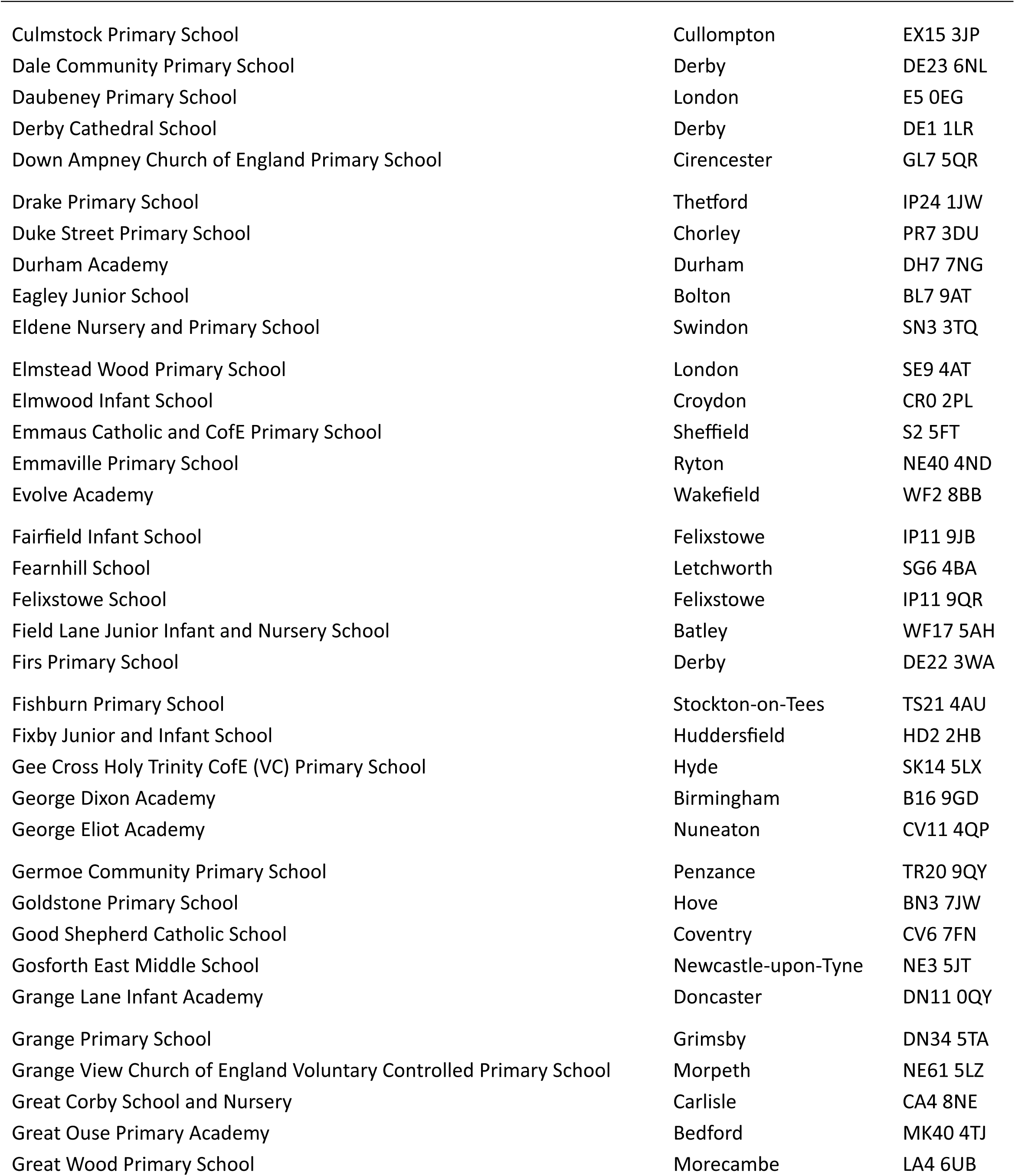
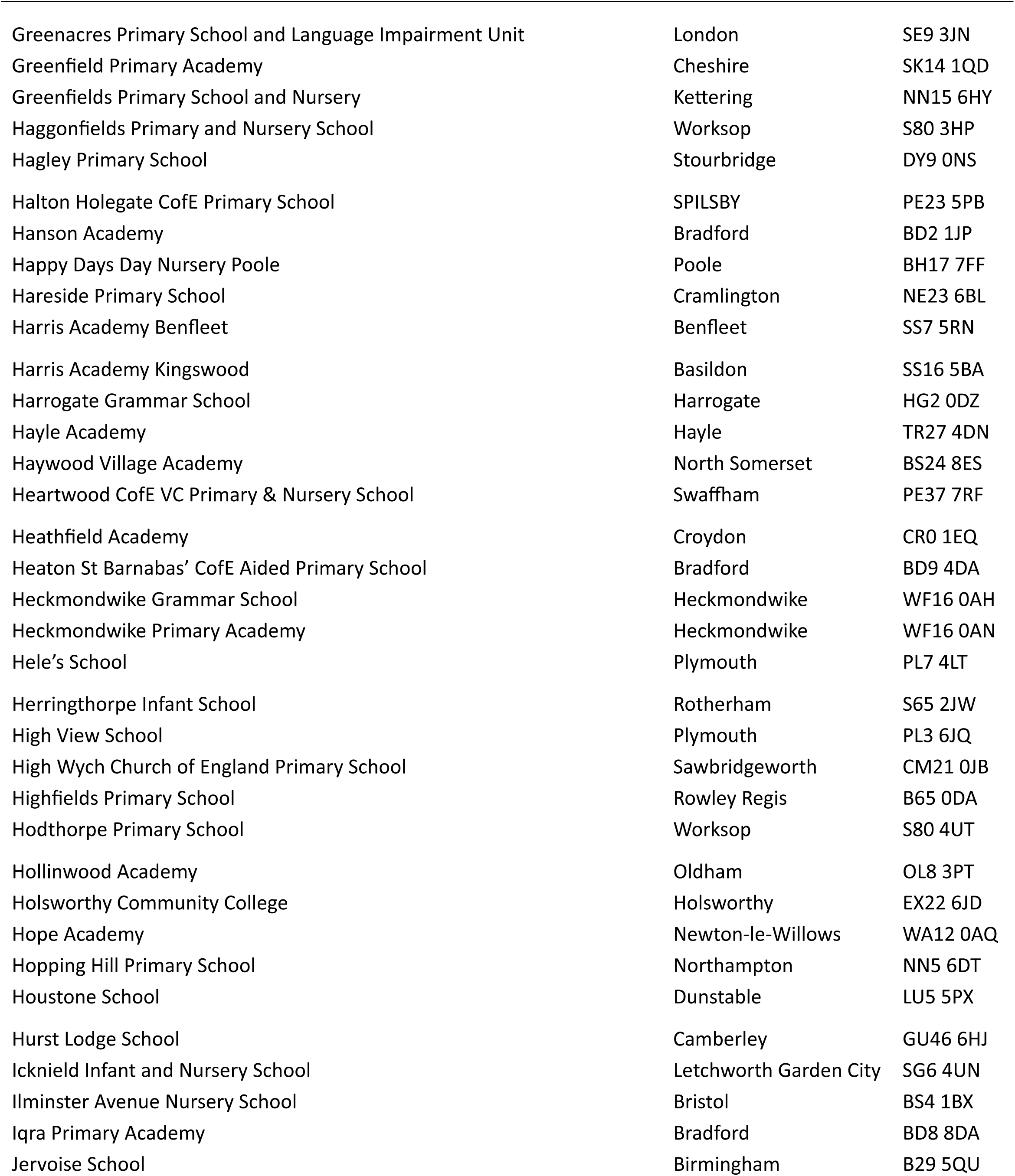
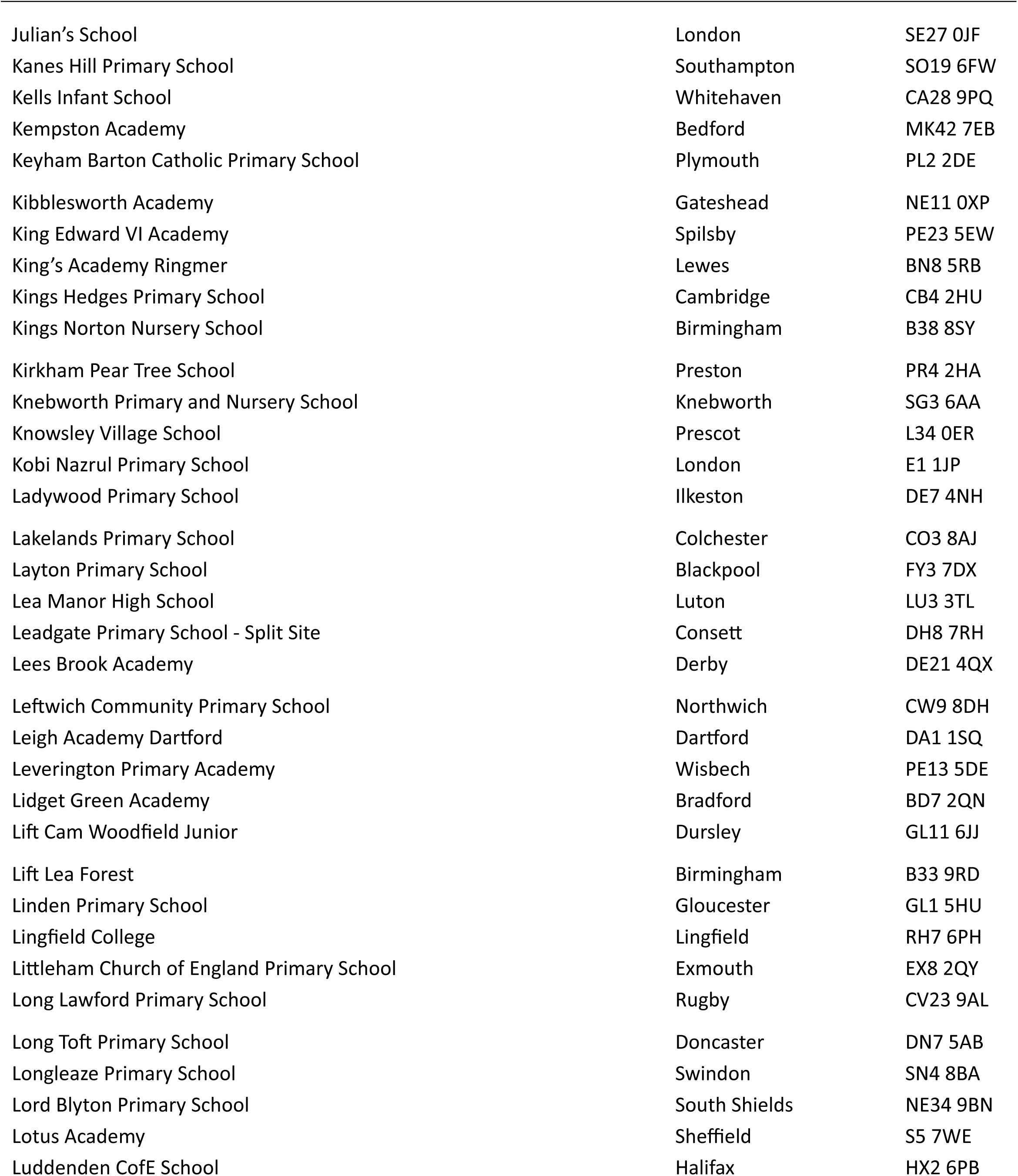
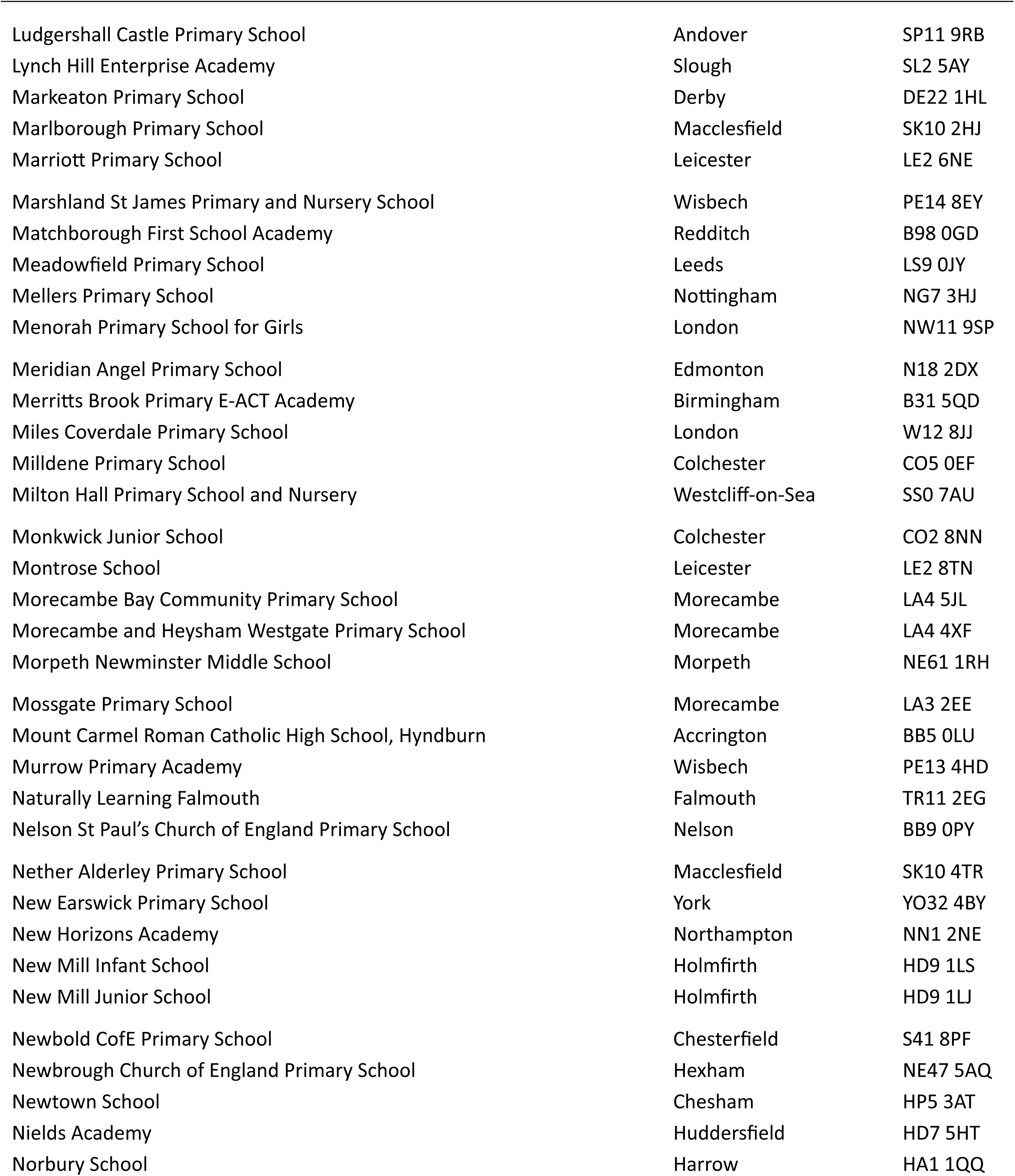
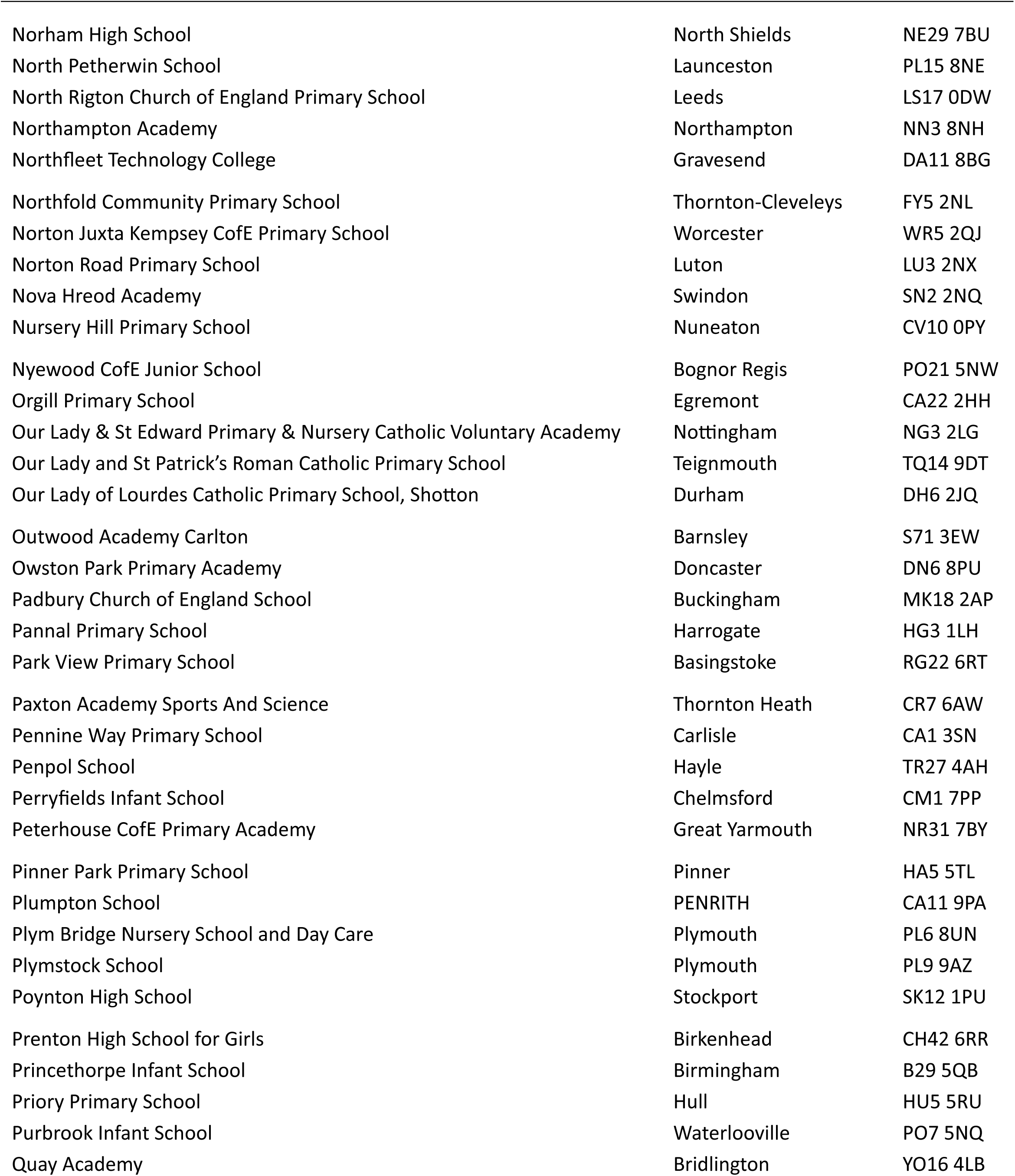
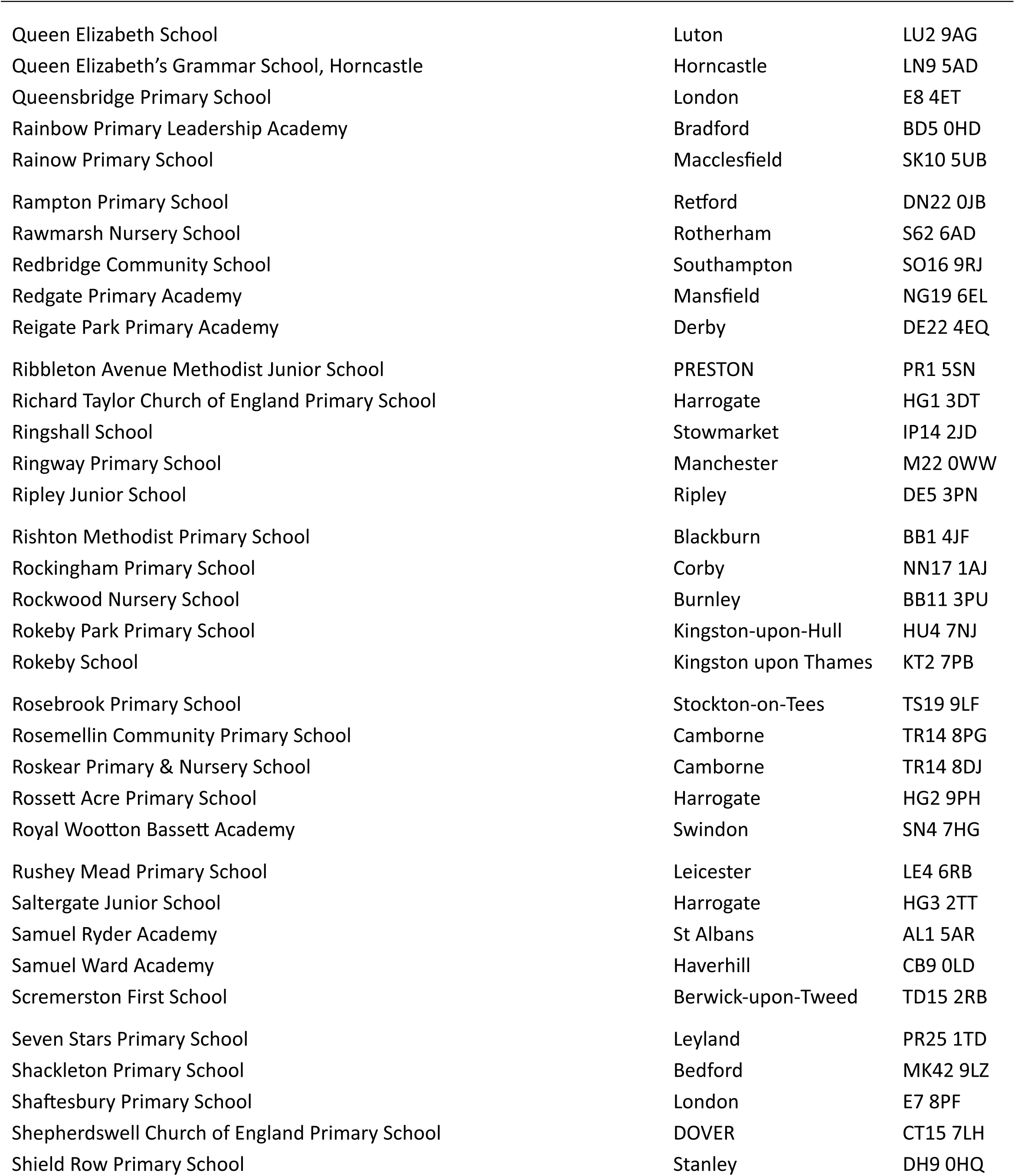
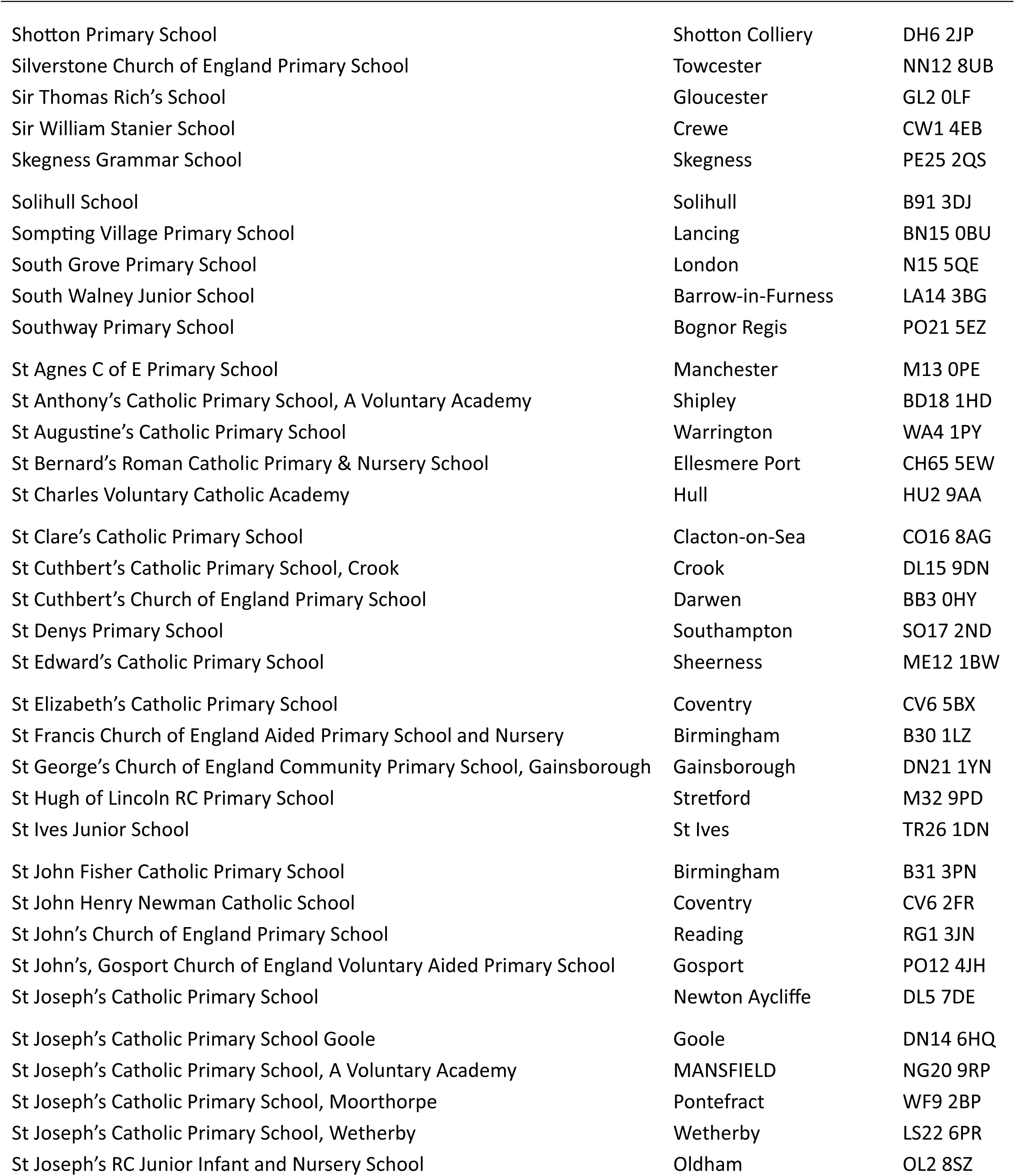
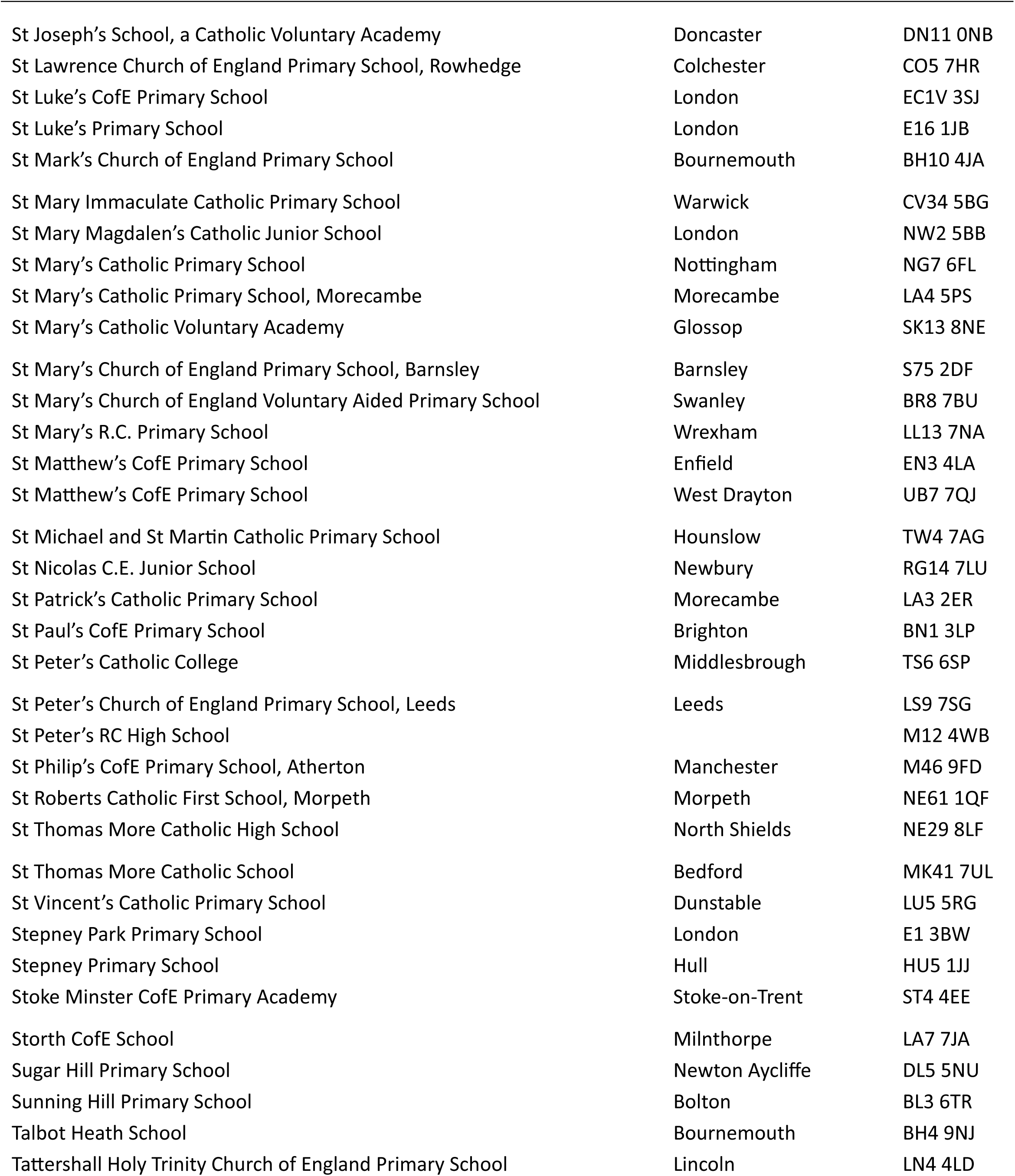
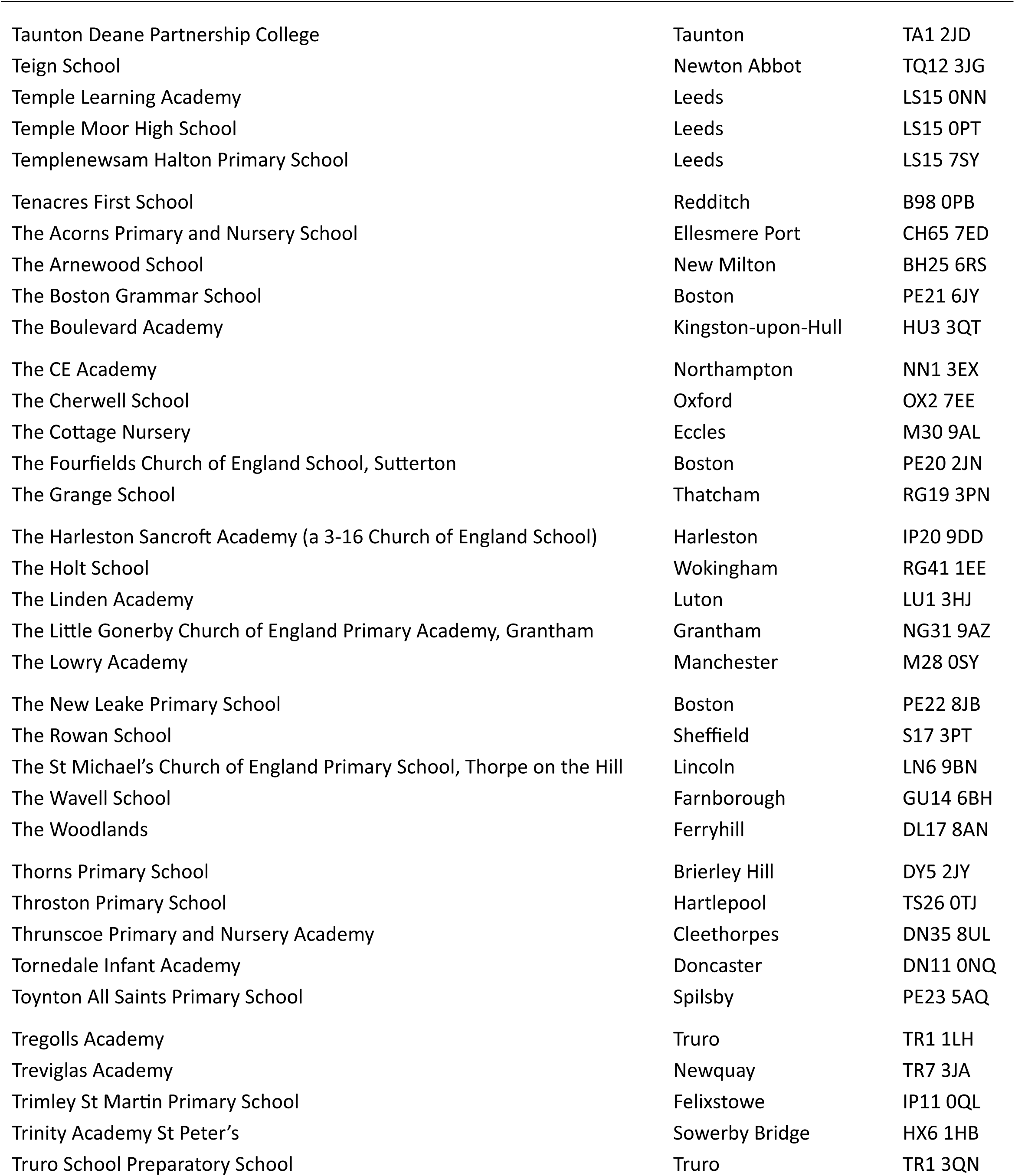
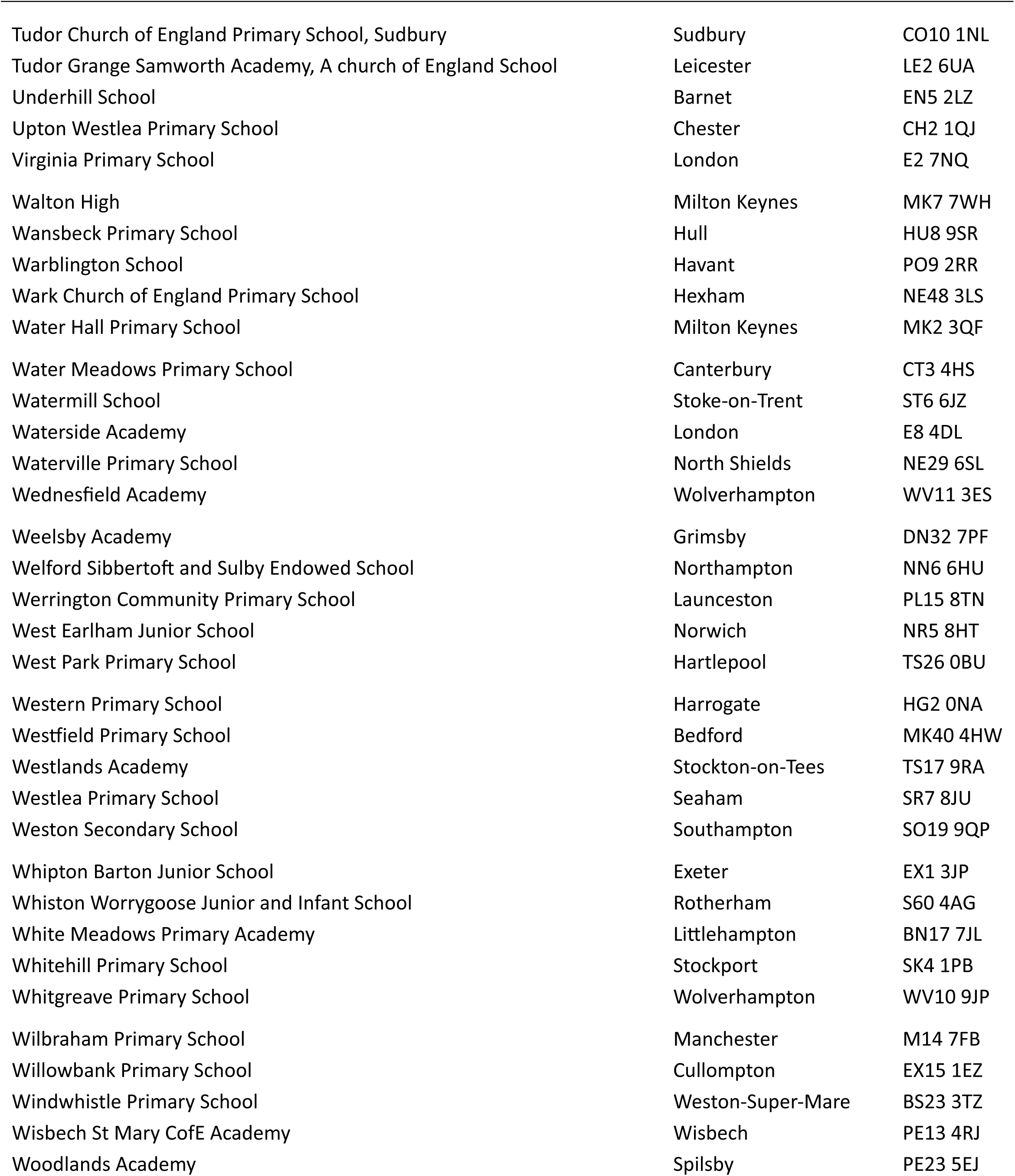
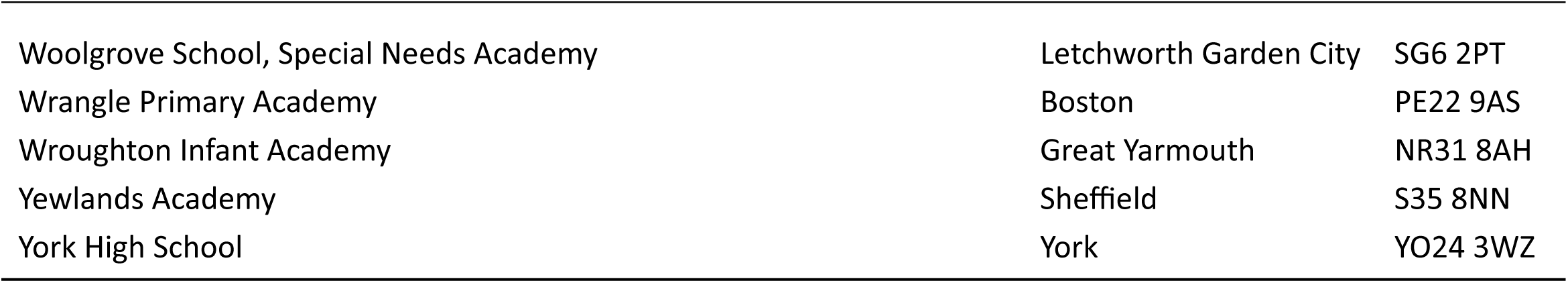

| Establishment Name | Town | Postcode |
|---|---|---|
| APTCOO - A Place to Call Our Own | Newark | NG22 9EX |
| Accrington Peel Park Primary School | Accrington | BB5 6QR |
| Alford Primary School | Alford | LN13 9BJ |
| Allerton Bywater Primary School | Castleford | WF10 2DR |
| Alumwell Nursery School | Walsall | WS2 9UP |
| Anson Primary School | London | NW2 4AB |
| Ark Orchard Head Primary School | Pontefract | WF8 2NJ |
| Armathwaite School | Carlisle | CA4 9PW |
| Ash Grove Academy | Macclesfield | SK11 7TF |
| Ashton-on-Mersey School | Sale | M33 5BP |
| Aughton Primary Academy | Sheffield | S26 3XQ |
| Avonmouth Church of England Primary School and Nursery | Bristol | BS11 9LG |
| Aylesbury UTC | Aylesbury | HP21 8PB |
| Bantock Primary School | Wolverhampton | WV3 0HY |
| Barrowcliff School | Scarborough | YO12 6NQ |
| Bayards Hill School | Oxford | OX3 9NU |
| Beacon High | London | N7 0JG |
| Beaumont School | St Albans | AL4 0XB |
| Benjamin Adlard Primary School | Gainsborough | DN21 1DB |
| Bentley Church of England Voluntary Controlled Primary School | Ipswich | IP9 2BT |
| Berrycoombe School | Bodmin | PL31 2PH |
| Beverley High School | Beverley | HU17 9EX |
| Birkdale High School | Southport | PR8 3DT |
| Bishop Challoner Catholic Secondary School | Basingstoke | RG22 6SR |
| Bishop David Sheppard Church of England Primary School | Southport | PR9 7BZ |
| Bishop Ullathorne Catholic School | Coventry | CV3 6BH |
| Bishopsteignton School | Teignmouth | TQ14 9RJ |
| Blackwood School | Sutton Coldfield | B74 3PH |
| Bohunt Horsham | Horsham | RH12 6AP |
| Bournemouth School for Girls | Bournemouth | BH8 9UJ |
| Brandhall Primary School | Oldbury | B68 0SH |
| Bredon Hill Academy | Evesham | WR11 7SW |
| Broad Oak Primary School | Manchester | M20 5QB |
| Brompton Academy | Gillingham | ME7 5HT |
| Brompton-Westbrook Primary School | Gillingham | ME7 5DQ |
| Brown Clee CofE Primary School | Bridgnorth | WV16 6SS |
| Bullion Lane Primary School | Chester le Street | DH2 2DP |
| Burlington Junior School | Bridlington | YO16 7AQ |
| Burnhope Primary School | Durham | DH7 0AG |
| Burnley St Stephen’s Church of England Voluntary Aided Primary School | Burnley | BB11 3EJ |
| Burnside Academy Inspires | Houghton le Spring | DH4 5HB |
| Burnside Primary School | Cramlington | NE23 1XZ |
| Caister Academy | Great Yarmouth | NR30 5LS |
| Camden Primary Pupil Referral Unit | London | NW1 3EX |
| Cape Cornwall School | Penzance | TR19 7JX |
| Cape Primary School | Smethwick | B66 4SH |
| Carlton Bolling | Bradford | BD3 0DU |
| Carr Hill High School | Preston | PR4 2ST |
| Carr Junior School | York | YO26 5QA |
| Charnwood Primary School | Leicester | LE2 0HE |
| Cheadle Primary School | Stoke-on-Trent | ST10 1EN |
| Cherry Tree School | Warrington | WA13 0NX |
| Chilton Academy | Ferryhill | DL17 0PT |
| Chilton Community Primary School | Stowmarket | IP14 1NN |
| Chorley St James’ Church of England Primary School | Chorley | PR6 0TE |
| Christ Church Church of England Academy | Shipley | BD18 2NT |
| Christ Church CofE Primary School | North Shields | NE30 2AD |
| Christ Church CofE Primary School | Chesterfield | S41 7JU |
| Christ The King Catholic Primary School, A Voluntary Academy | Leeds | LS13 2DX |
| City of Peterborough Academy | Peterborough | PE1 5LQ |
| Clapgate Primary School | Leeds | LS10 4AW |
| Co-op Academy Manchester | Manchester | M9 0WQ |
| Co-op Academy Medlock | Manchester | M13 9UJ |
| Colneis Junior School | Felixstowe | IP11 9HH |
| Coppice Valley Primary School | Harrogate | HG1 2DN |
| Corbridge Middle School | Corbridge | NE45 5HX |
| Cragside Primary School | Newcastle-upon-Tyne | NE7 7EL |
| Crofton Infant School | Wakefield | WF4 1NG |
| Crookesbroom Primary Academy | Doncaster | DN7 6JP |
| Crowle Primary Academy | Crowle | DN17 4ET |
| Culmstock Primary School | Cullompton | EX15 3JP |
| Dale Community Primary School | Derby | DE23 6NL |
| Daubeney Primary School | London | E5 0EG |
| Derby Cathedral School | Derby | DE1 1LR |
| Down Ampney Church of England Primary School | Cirencester | GL7 5QR |
| Drake Primary School | Thetford | IP24 1JW |
| Duke Street Primary School | Chorley | PR7 3DU |
| Durham Academy | Durham | DH7 7NG |
| Eagley Junior School | Bolton | BL7 9AT |
| Eldene Nursery and Primary School | Swindon | SN3 3TQ |
| Elmstead Wood Primary School | London | SE9 4AT |
| Elmwood Infant School | Croydon | CR0 2PL |
| Emmaus Catholic and CofE Primary School | Sheffield | S2 5FT |
| Emmaville Primary School | Ryton | NE40 4ND |
| Evolve Academy | Wakefield | WF2 8BB |
| Fairfield Infant School | Felixstowe | IP11 9JB |
| Fearnhill School | Letchworth | SG6 4BA |
| Felixstowe School | Felixstowe | IP11 9QR |
| Field Lane Junior Infant and Nursery School | Batley | WF17 5AH |
| Firs Primary School | Derby | DE22 3WA |
| Fishburn Primary School | Stockton-on-Tees | TS21 4AU |
| Fixby Junior and Infant School | Huddersfield | HD2 2HB |
| Gee Cross Holy Trinity CofE (VC) Primary School | Hyde | SK14 5LX |
| George Dixon Academy | Birmingham | B16 9GD |
| George Eliot Academy | Nuneaton | CV11 4QP |
| Germoe Community Primary School | Penzance | TR20 9QY |
| Goldstone Primary School | Hove | BN3 7JW |
| Good Shepherd Catholic School | Coventry | CV6 7FN |
| Gosforth East Middle School | Newcastle-upon-Tyne | NE3 5JT |
| Grange Lane Infant Academy | Doncaster | DN11 0QY |
| Grange Primary School | Grimsby | DN34 5TA |
| Grange View Church of England Voluntary Controlled Primary School | Morpeth | NE61 5LZ |
| Great Corby School and Nursery | Carlisle | CA4 8NE |
| Great Ouse Primary Academy | Bedford | MK40 4TJ |
| Great Wood Primary School | Morecambe | LA4 6UB |
| Greenacres Primary School and Language Impairment Unit | London | SE9 3JN |
| Greenfield Primary Academy | Cheshire | SK14 1QD |
| Greenfields Primary School and Nursery | Kettering | NN15 6HY |
| Haggonfields Primary and Nursery School | Worksop | S80 3HP |
| Hagley Primary School | Stourbridge | DY9 0NS |
| Halton Holegate CofE Primary School | SPILSBY | PE23 5PB |
| Hanson Academy | Bradford | BD2 1JP |
| Happy Days Day Nursery Poole | Poole | BH17 7FF |
| Hareside Primary School | Cramlington | NE23 6BL |
| Harris Academy Benfleet | Benfleet | SS7 5RN |
| Harris Academy Kingswood | Basildon | SS16 5BA |
| Harrogate Grammar School | Harrogate | HG2 0DZ |
| Hayle Academy | Hayle | TR27 4DN |
| Haywood Village Academy | North Somerset | BS24 8ES |
| Heartwood CofE VC Primary & Nursery School | Swaffham | PE37 7RF |
| Heathfield Academy | Croydon | CR0 1EQ |
| Heaton St Barnabas’ CofE Aided Primary School | Bradford | BD9 4DA |
| Heckmondwike Grammar School | Heckmondwike | WF16 0AH |
| Heckmondwike Primary Academy | Heckmondwike | WF16 0AN |
| Hele’s School | Plymouth | PL7 4LT |
| Herringthorpe Infant School | Rotherham | S65 2JW |
| High View School | Plymouth | PL3 6JQ |
| High Wych Church of England Primary School | Sawbridgeworth | CM21 0JB |
| Highfields Primary School | Rowley Regis | B65 0DA |
| Hodthorpe Primary School | Worksop | S80 4UT |
| Hollinwood Academy | Oldham | OL8 3PT |
| Holsworthy Community College | Holsworthy | EX22 6JD |
| Hope Academy | Newton-le-Willows | WA12 0AQ |
| Hopping Hill Primary School | Northampton | NN5 6DT |
| Houstone School | Dunstable | LU5 5PX |
| Hurst Lodge School | Camberley | GU46 6HJ |
| Icknield Infant and Nursery School | Letchworth Garden City | SG6 4UN |
| Ilminster Avenue Nursery School | Bristol | BS4 1BX |
| Iqra Primary Academy | Bradford | BD8 8DA |
| Jervoise School | Birmingham | B29 5QU |
| Julian’s School | London | SE27 0JF |
| Kanes Hill Primary School | Southampton | SO19 6FW |
| Kells Infant School | Whitehaven | CA28 9PQ |
| Kempston Academy | Bedford | MK42 7EB |
| Keyham Barton Catholic Primary School | Plymouth | PL2 2DE |
| Kibblesworth Academy | Gateshead | NE11 0XP |
| King Edward VI Academy | Spilsby | PE23 5EW |
| King’s Academy Ringmer | Lewes | BN8 5RB |
| Kings Hedges Primary School | Cambridge | CB4 2HU |
| Kings Norton Nursery School | Birmingham | B38 8SY |
| Kirkham Pear Tree School | Preston | PR4 2HA |
| Knebworth Primary and Nursery School | Knebworth | SG3 6AA |
| Knowsley Village School | Prescot | L34 0ER |
| Kobi Nazrul Primary School | London | E1 1JP |
| Ladywood Primary School | Ilkeston | DE7 4NH |
| Lakelands Primary School | Colchester | CO3 8AJ |
| Layton Primary School | Blackpool | FY3 7DX |
| Lea Manor High School | Luton | LU3 3TL |
| Leadgate Primary School - Split Site | Consett | DH8 7RH |
| Lees Brook Academy | Derby | DE21 4QX |
| Leftwich Community Primary School | Northwich | CW9 8DH |
| Leigh Academy Dartford | Dartford | DA1 1SQ |
| Leverington Primary Academy | Wisbech | PE13 5DE |
| Lidget Green Academy | Bradford | BD7 2QN |
| Lift Cam Woodfield Junior | Dursley | GL11 6JJ |
| Lift Lea Forest | Birmingham | B33 9RD |
| Linden Primary School | Gloucester | GL1 5HU |
| Lingfield College | Lingfield | RH7 6PH |
| Littleham Church of England Primary School | Exmouth | EX8 2QY |
| Long Lawford Primary School | Rugby | CV23 9AL |
| Long Toft Primary School | Doncaster | DN7 5AB |
| Longleaze Primary School | Swindon | SN4 8BA |
| Lord Blyton Primary School | South Shields | NE34 9BN |
| Lotus Academy | Sheffield | S5 7WE |
| Luddenden CofE School | Halifax | HX2 6PB |
| Ludgershall Castle Primary School | Andover | SP11 9RB |
| Lynch Hill Enterprise Academy | Slough | SL2 5AY |
| Markeaton Primary School | Derby | DE22 1HL |
| Marlborough Primary School | Macclesfield | SK10 2HJ |
| Marriott Primary School | Leicester | LE2 6NE |
| Marshland St James Primary and Nursery School | Wisbech | PE14 8EY |
| Matchborough First School Academy | Redditch | B98 0GD |
| Meadowfield Primary School | Leeds | LS9 0JY |
| Mellers Primary School | Nottingham | NG7 3HJ |
| Menorah Primary School for Girls | London | NW11 9SP |
| Meridian Angel Primary School | Edmonton | N18 2DX |
| Merritts Brook Primary E-ACT Academy | Birmingham | B31 5QD |
| Miles Coverdale Primary School | London | W12 8JJ |
| Milldene Primary School | Colchester | CO5 0EF |
| Milton Hall Primary School and Nursery | Westcliff-on-Sea | SS0 7AU |
| Monkwick Junior School | Colchester | CO2 8NN |
| Montrose School | Leicester | LE2 8TN |
| Morecambe Bay Community Primary School | Morecambe | LA4 5JL |
| Morecambe and Heysham Westgate Primary School | Morecambe | LA4 4XF |
| Morpeth Newminster Middle School | Morpeth | NE61 1RH |
| Mossgate Primary School | Morecambe | LA3 2EE |
| Mount Carmel Roman Catholic High School, Hyndburn | Accrington | BB5 0LU |
| Murrow Primary Academy | Wisbech | PE13 4HD |
| Naturally Learning Falmouth | Falmouth | TR11 2EG |
| Nelson St Paul’s Church of England Primary School | Nelson | BB9 0PY |
| Nether Alderley Primary School | Macclesfield | SK10 4TR |
| New Earswick Primary School | York | YO32 4BY |
| New Horizons Academy | Northampton | NN1 2NE |
| New Mill Infant School | Holmfirth | HD9 1LS |
| New Mill Junior School | Holmfirth | HD9 1LJ |
| Newbold CofE Primary School | Chesterfield | S41 8PF |
| Newbrough Church of England Primary School | Hexham | NE47 5AQ |
| Newtown School | Chesham | HP5 3AT |
| Nields Academy | Huddersfield | HD7 5HT |
| Norbury School | Harrow | HA1 1QQ |
| Norham High School | North Shields | NE29 7BU |
| North Petherwin School | Launceston | PL15 8NE |
| North Rigton Church of England Primary School | Leeds | LS17 0DW |
| Northampton Academy | Northampton | NN3 8NH |
| Northfleet Technology College | Gravesend | DA11 8BG |
| Northfold Community Primary School | Thornton-Cleveleys | FY5 2NL |
| Norton Juxta Kempsey CofE Primary School | Worcester | WR5 2QJ |
| Norton Road Primary School | Luton | LU3 2NX |
| Nova Hreod Academy | Swindon | SN2 2NQ |
| Nursery Hill Primary School | Nuneaton | CV10 0PY |
| Nyewood CofE Junior School | Bognor Regis | PO21 5NW |
| Orgill Primary School | Egremont | CA22 2HH |
| Our Lady & St Edward Primary & Nursery Catholic Voluntary Academy | Nottingham | NG3 2LG |
| Our Lady and St Patrick’s Roman Catholic Primary School | Teignmouth | TQ14 9DT |
| Our Lady of Lourdes Catholic Primary School, Shotton | Durham | DH6 2JQ |
| Outwood Academy Carlton | Barnsley | S71 3EW |
| Owston Park Primary Academy | Doncaster | DN6 8PU |
| Padbury Church of England School | Buckingham | MK18 2AP |
| Pannal Primary School | Harrogate | HG3 1LH |
| Park View Primary School | Basingstoke | RG22 6RT |
| Paxton Academy Sports And Science | Thornton Heath | CR7 6AW |
| Pennine Way Primary School | Carlisle | CA1 3SN |
| Penpol School | Hayle | TR27 4AH |
| Perryfields Infant School | Chelmsford | CM1 7PP |
| Peterhouse CofE Primary Academy | Great Yarmouth | NR31 7BY |
| Pinner Park Primary School | Pinner | HA5 5TL |
| Plumpton School | PENRITH | CA11 9PA |
| Plym Bridge Nursery School and Day Care | Plymouth | PL6 8UN |
| Plymstock School | Plymouth | PL9 9AZ |
| Poynton High School | Stockport | SK12 1PU |
| Prenton High School for Girls | Birkenhead | CH42 6RR |
| Princethorpe Infant School | Birmingham | B29 5QB |
| Priory Primary School | Hull | HU5 5RU |
| Purbrook Infant School | Waterlooville | PO7 5NQ |
| Quay Academy | Bridlington | YO16 4LB |
| Queen Elizabeth School | Luton | LU2 9AG |
| Queen Elizabeth’s Grammar School, Horncastle | Horncastle | LN9 5AD |
| Queensbridge Primary School | London | E8 4ET |
| Rainbow Primary Leadership Academy | Bradford | BD5 0HD |
| Rainow Primary School | Macclesfield | SK10 5UB |
| Rampton Primary School | Retford | DN22 0JB |
| Rawmarsh Nursery School | Rotherham | S62 6AD |
| Redbridge Community School | Southampton | SO16 9RJ |
| Redgate Primary Academy | Mansfield | NG19 6EL |
| Reigate Park Primary Academy | Derby | DE22 4EQ |
| Ribbleton Avenue Methodist Junior School | PRESTON | PR1 5SN |
| Richard Taylor Church of England Primary School | Harrogate | HG1 3DT |
| Ringshall School | Stowmarket | IP14 2JD |
| Ringway Primary School | Manchester | M22 0WW |
| Ripley Junior School | Ripley | DE5 3PN |
| Rishton Methodist Primary School | Blackburn | BB1 4JF |
| Rockingham Primary School | Corby | NN17 1AJ |
| Rockwood Nursery School | Burnley | BB11 3PU |
| Rokeby Park Primary School | Kingston-upon-Hull | HU4 7NJ |
| Rokeby School | Kingston upon Thames | KT2 7PB |
| Rosebrook Primary School | Stockton-on-Tees | TS19 9LF |
| Rosemellin Community Primary School | Camborne | TR14 8PG |
| Roskear Primary & Nursery School | Camborne | TR14 8DJ |
| Rossett Acre Primary School | Harrogate | HG2 9PH |
| Royal Wootton Bassett Academy | Swindon | SN4 7HG |
| Rushey Mead Primary School | Leicester | LE4 6RB |
| Saltergate Junior School | Harrogate | HG3 2TT |
| Samuel Ryder Academy | St Albans | AL1 5AR |
| Samuel Ward Academy | Haverhill | CB9 0LD |
| Scremerston First School | Berwick-upon-Tweed | TD15 2RB |
| Seven Stars Primary School | Leyland | PR25 1TD |
| Shackleton Primary School | Bedford | MK42 9LZ |
| Shaftesbury Primary School | London | E7 8PF |
| Shepherdswell Church of England Primary School | DOVER | CT15 7LH |
| Shield Row Primary School | Stanley | DH9 0HQ |
| Shotton Primary School | Shotton Colliery | DH6 2JP |
| Silverstone Church of England Primary School | Towcester | NN12 8UB |
| Sir Thomas Rich’s School | Gloucester | GL2 0LF |
| Sir William Stanier School | Crewe | CW1 4EB |
| Skegness Grammar School | Skegness | PE25 2QS |
| Solihull School | Solihull | B91 3DJ |
| Sompting Village Primary School | Lancing | BN15 0BU |
| South Grove Primary School | London | N15 5QE |
| South Walney Junior School | Barrow-in-Furness | LA14 3BG |
| Southway Primary School | Bognor Regis | PO21 5EZ |
| St Agnes C of E Primary School | Manchester | M13 0PE |
| St Anthony’s Catholic Primary School, A Voluntary Academy | Shipley | BD18 1HD |
| St Augustine’s Catholic Primary School | Warrington | WA4 1PY |
| St Bernard’s Roman Catholic Primary & Nursery School | Ellesmere Port | CH65 5EW |
| St Charles Voluntary Catholic Academy | Hull | HU2 9AA |
| St Clare’s Catholic Primary School | Clacton-on-Sea | CO16 8AG |
| St Cuthbert’s Catholic Primary School, Crook | Crook | DL15 9DN |
| St Cuthbert’s Church of England Primary School | Darwen | BB3 0HY |
| St Denys Primary School | Southampton | SO17 2ND |
| St Edward’s Catholic Primary School | Sheerness | ME12 1BW |
| St Elizabeth’s Catholic Primary School | Coventry | CV6 5BX |
| St Francis Church of England Aided Primary School and Nursery | Birmingham | B30 1LZ |
| St George’s Church of England Community Primary School, Gainsborough | Gainsborough | DN21 1YN |
| St Hugh of Lincoln RC Primary School | Stretford | M32 9PD |
| St Ives Junior School | St Ives | TR26 1DN |
| St John Fisher Catholic Primary School | Birmingham | B31 3PN |
| St John Henry Newman Catholic School | Coventry | CV6 2FR |
| St John’s Church of England Primary School | Reading | RG1 3JN |
| St John’s, Gosport Church of England Voluntary Aided Primary School | Gosport | PO12 4JH |
| St Joseph’s Catholic Primary School | Newton Aycliffe | DL5 7DE |
| St Joseph’s Catholic Primary School Goole | Goole | DN14 6HQ |
| St Joseph’s Catholic Primary School, A Voluntary Academy | MANSFIELD | NG20 9RP |
| St Joseph’s Catholic Primary School, Moorthorpe | Pontefract | WF9 2BP |
| St Joseph’s Catholic Primary School, Wetherby | Wetherby | LS22 6PR |
| St Joseph’s RC Junior Infant and Nursery School | Oldham | OL2 8SZ |
| St Joseph’s School, a Catholic Voluntary Academy | Doncaster | DN11 0NB |
| St Lawrence Church of England Primary School, Rowhedge | Colchester | CO5 7HR |
| St Luke’s CofE Primary School | London | EC1V 3SJ |
| St Luke’s Primary School | London | E16 1JB |
| St Mark’s Church of England Primary School | Bournemouth | BH10 4JA |
| St Mary Immaculate Catholic Primary School | Warwick | CV34 5BG |
| St Mary Magdalen’s Catholic Junior School | London | NW2 5BB |
| St Mary’s Catholic Primary School | Nottingham | NG7 6FL |
| St Mary’s Catholic Primary School, Morecambe | Morecambe | LA4 5PS |
| St Mary’s Catholic Voluntary Academy | Glossop | SK13 8NE |
| St Mary’s Church of England Primary School, Barnsley | Barnsley | S75 2DF |
| St Mary’s Church of England Voluntary Aided Primary School | Swanley | BR8 7BU |
| St Mary’s R.C. Primary School | Wrexham | LL13 7NA |
| St Matthew’s CofE Primary School | Enfield | EN3 4LA |
| St Matthew’s CofE Primary School | West Drayton | UB7 7QJ |
| St Michael and St Martin Catholic Primary School | Hounslow | TW4 7AG |
| St Nicolas C.E. Junior School | Newbury | RG14 7LU |
| St Patrick’s Catholic Primary School | Morecambe | LA3 2ER |
| St Paul’s CofE Primary School | Brighton | BN1 3LP |
| St Peter’s Catholic College | Middlesbrough | TS6 6SP |
| St Peter’s Church of England Primary School, Leeds | Leeds | LS9 7SG |
| St Peter’s RC High School |  | M12 4WB |
| St Philip’s CofE Primary School, Atherton | Manchester | M46 9FD |
| St Roberts Catholic First School, Morpeth | Morpeth | NE61 1QF |
| St Thomas More Catholic High School | North Shields | NE29 8LF |
| St Thomas More Catholic School | Bedford | MK41 7UL |
| St Vincent’s Catholic Primary School | Dunstable | LU5 5RG |
| Stepney Park Primary School | London | E1 3BW |
| Stepney Primary School | Hull | HU5 1JJ |
| Stoke Minster CofE Primary Academy | Stoke-on-Trent | ST4 4EE |
| Storth CofE School | Milnthorpe | LA7 7JA |
| Sugar Hill Primary School | Newton Aycliffe | DL5 5NU |
| Sunning Hill Primary School | Bolton | BL3 6TR |
| Talbot Heath School | Bournemouth | BH4 9NJ |
| Tattershall Holy Trinity Church of England Primary School | Lincoln | LN4 4LD |
| Taunton Deane Partnership College | Taunton | TA1 2JD |
| Teign School | Newton Abbot | TQ12 3JG |
| Temple Learning Academy | Leeds | LS15 0NN |
| Temple Moor High School | Leeds | LS15 0PT |
| Templenewsam Halton Primary School | Leeds | LS15 7SY |
| Tenacres First School | Redditch | B98 0PB |
| The Acorns Primary and Nursery School | Ellesmere Port | CH65 7ED |
| The Arnewood School | New Milton | BH25 6RS |
| The Boston Grammar School | Boston | PE21 6JY |
| The Boulevard Academy | Kingston-upon-Hull | HU3 3QT |
| The CE Academy | Northampton | NN1 3EX |
| The Cherwell School | Oxford | OX2 7EE |
| The Cottage Nursery | Eccles | M30 9AL |
| The Fourfields Church of England School, Sutterton | Boston | PE20 2JN |
| The Grange School | Thatcham | RG19 3PN |
| The Harleston Sancroft Academy (a 3-16 Church of England School) | Harleston | IP20 9DD |
| The Holt School | Wokingham | RG41 1EE |
| The Linden Academy | Luton | LU1 3HJ |
| The Little Gonerby Church of England Primary Academy, Grantham | Grantham | NG31 9AZ |
| The Lowry Academy | Manchester | M28 0SY |
| The New Leake Primary School | Boston | PE22 8JB |
| The Rowan School | Sheffield | S17 3PT |
| The St Michael’s Church of England Primary School, Thorpe on the Hill | Lincoln | LN6 9BN |
| The Wavell School | Farnborough | GU14 6BH |
| The Woodlands | Ferryhill | DL17 8AN |
| Thorns Primary School | Brierley Hill | DY5 2JY |
| Throston Primary School | Hartlepool | TS26 0TJ |
| Thrunscoe Primary and Nursery Academy | Cleethorpes | DN35 8UL |
| Tornedale Infant Academy | Doncaster | DN11 0NQ |
| Toynton All Saints Primary School | Spilsby | PE23 5AQ |
| Tregolls Academy | Truro | TR1 1LH |
| Treviglas Academy | Newquay | TR7 3JA |
| Trimley St Martin Primary School | Felixstowe | IP11 0QL |
| Trinity Academy St Peter’s | Sowerby Bridge | HX6 1HB |
| Truro School Preparatory School | Truro | TR1 3QN |
| Tudor Church of England Primary School, Sudbury | Sudbury | CO10 1NL |
| Tudor Grange Samworth Academy, A church of England School | Leicester | LE2 6UA |
| Underhill School | Barnet | EN5 2LZ |
| Upton Westlea Primary School | Chester | CH2 1QJ |
| Virginia Primary School | London | E2 7NQ |
| Walton High | Milton Keynes | MK7 7WH |
| Wansbeck Primary School | Hull | HU8 9SR |
| Warblington School | Havant | PO9 2RR |
| Wark Church of England Primary School | Hexham | NE48 3LS |
| Water Hall Primary School | Milton Keynes | MK2 3QF |
| Water Meadows Primary School | Canterbury | CT3 4HS |
| Watermill School | Stoke-on-Trent | ST6 6JZ |
| Waterside Academy | London | E8 4DL |
| Waterville Primary School | North Shields | NE29 6SL |
| Wednesfield Academy | Wolverhampton | WV11 3ES |
| Weelsby Academy | Grimsby | DN32 7PF |
| Welford Sibbertoft and Sulby Endowed School | Northampton | NN6 6HU |
| Werrington Community Primary School | Launceston | PL15 8TN |
| West Earlham Junior School | Norwich | NR5 8HT |
| West Park Primary School | Hartlepool | TS26 0BU |
| Western Primary School | Harrogate | HG2 0NA |
| Westfield Primary School | Bedford | MK40 4HW |
| Westlands Academy | Stockton-on-Tees | TS17 9RA |
| Westlea Primary School | Seaham | SR7 8JU |
| Weston Secondary School | Southampton | SO19 9QP |
| Whipton Barton Junior School | Exeter | EX1 3JP |
| Whiston Worrygoose Junior and Infant School | Rotherham | S60 4AG |
| White Meadows Primary Academy | Littlehampton | BN17 7JL |
| Whitehill Primary School | Stockport | SK4 1PB |
| Whitgreave Primary School | Wolverhampton | WV10 9JP |
| Wilbraham Primary School | Manchester | M14 7FB |
| Willowbank Primary School | Cullompton | EX15 1EZ |
| Windwhistle Primary School | Weston-Super-Mare | BS23 3TZ |
| Wisbech St Mary CofE Academy | Wisbech | PE13 4RJ |
| Woodlands Academy | Spilsby | PE23 5EJ |
| Woolgrove School, Special Needs Academy | Letchworth Garden City | SG6 2PT |
| Wrangle Primary Academy | Boston | PE22 9AS |
| Wroughton Infant Academy | Great Yarmouth | NR31 8AH |
| Yewlands Academy | Sheffield | S35 8NN |
| York High School | York | YO24 3WZ |

